# KRAS inhibition with NK-cell engager immunotherapy overcome spatial exclusion and resistance to natural cytotoxicity in pancreatic cancer

**DOI:** 10.64898/2026.12.22.776204

**Authors:** Paarth B. Dodhiawala, Christopher D. Zahm, Bin Zhang, Yvette Soignier, Collin Madden, Salena Fischer, Brianna teDuits, Laura Bendzick, Martin Felices, Jeffrey S. Miller, Frank Cichocki, Paolo P. Provenzano

## Abstract

*KRAS* mutations occur in >90% of pancreatic ductal adenocarcinomas (PDAC), a malignancy resistant to immunotherapy. Here, we identify spatial-exclusion and resistance to natural cytotoxicity as distinct barriers to natural killer (NK) cell immunotherapy. Higher NK cell infiltration is associated with improved patient survival, yet spatial and live imaging reveals sequestration of NK cells in collagen-rich stroma, effectively limiting tumor-cell engagement. Combination with KRAS inhibition (KRASi) induced tumor-cell expression of CXCL10/11 and NKG2D ligands. This promoted CXCR3^+^ NK cell recruitment and cytotoxicity but could not fully overcome tumor-intrinsic resistance to natural cytotoxicity. Accordingly, combining KRASi with a B7-H3-targeted Tri-Specific Killer Engager (TriKE) mobilized NK cells and directed antigen-specific CD16-mediated cytotoxicity, resulting in maximal spheroid and patient-derived organoid killing. In resistant tumor models, combination therapy increased NK infiltration, prevented metastasis, and sustained tumor control. Our findings are informing a monotherapy trial and support investigating KRASi and TriKE combination therapy.

**SIGNIFICANCE:** PDAC resists NK cells through spatial exclusion and cytotoxic resistance. KRASi promotes NK-cell trafficking and natural cytotoxicity but fails in deeply refractory tumors. In such cases, our B7-H3-targeted TriKE redirects killing via CD16-mediated ADCC, and its combination with KRASi achieves sustained disease control, providing a strong rationale for clinical translation.

## INTRODUCTION

Pancreatic ductal adenocarcinoma (PDAC) is a highly aggressive malignancy, with a 5-year overall survival rate of ∼13%^1^. More than 90% of PDAC tumors are driven by oncogenic mutations in the Kirsten-rat sarcoma virus (*KRAS*) proto-oncogene. As such, the recent development of mutant KRAS or multi-selective RAS inhibitors are likely to improve PDAC patient outcomes^2^. Notably, the RAS(ON) inhibitor daraxonrasib demonstrated a near doubling of median overall survival compared with standard chemotherapy (HR: 0.4, P<0.0001) in patients with previously treated metastatic PDAC^3^, leading to its FDA approval. Yet, complete responses remain elusive^2^ and several pre-clinical studies have described the emergence of acquired resistance to KRAS blockade^4–6^. Therefore, additional therapeutic interventions that may synergize with KRAS blockade will be crucial for achieving durable disease control.

Beyond its canonical role in driving malignant proliferation and survival, oncogenic KRAS signaling contributes to the establishment of an immunosuppressive tumor microenvironment (TME)^7,8^. Pancreatic tumors are characterized by extensive desmoplasia, suppressive myeloid populations, and limited infiltration of functional cytotoxic lymphocytes, which collectively contribute to resistance to immunotherapy^9–11^. Early studies have established that KRAS inhibition remodels the PDAC TME by altering cancer-associated fibroblast (CAF) phenotypes, depleting immunosuppressive myeloid-derived suppressor cells (MDSCs) and shifting the macrophage landscape toward an antitumor M1-like phenotype, which together promote CD8⁺ T cell-mediated antitumor responses^12^. Moreover, KRAS^G12D^ inhibition has been shown to enhance tumor cell susceptibility to FAS-mediated killing by CD8⁺ T cells and improve responses to immune checkpoint blockade^13^. However, adaptive immune responses are often thwarted by tumor-intrinsic evasion mechanisms, including the downregulation of major histocompatibility complex (MHC) class I expression and antigen presentation on tumor cells. This highlights the importance of engaging innate immune effectors, such as natural killer (NK) cells, which can eliminate tumor cells independent of MHC antigen presentation^14^.

NK cells are cytotoxic innate lymphoid cells that play a key role in tumor surveillance^14,15^. Unlike conventional T cells, NK cells recognize tumor targets through the integration of signals from a repertoire of activating and inhibitory receptors that trigger different cytotoxic modalities^16^. In addition to recognizing and killing damaged or abnormal cells with downregulated MHC class I on their surface, NK cells can be activated by the presence of stress-induced ligands, such as UL-16 binding proteins (ULBPs), both of which occur through a mechanism known as natural cytotoxicity. NK cells can also induce death receptor-mediated apoptosis of target cells, mediated by tumor necrosis factor-related apoptosis-inducing ligand (TRAIL) and FAS-ligand signaling. Lastly, NK cells can perform antibody-dependent cell-mediated cytotoxicity (ADCC), a process in which NK cells bind and kill antibody opsonized target cells via their FcγRIIIA (CD16) receptor. This mechanism is activated by monoclonal antibody therapy as well as NK cell engager therapies, such as Tri-Specific Killer Engagers (TriKE), which can stimulate antigen-specific NK cell responses^17^. Tumor antigen-based recognition mechanisms provide opportunities to therapeutically redirect NK cell cytotoxicity towards malignant cells. However, the dense extracellular matrix and immunosuppressive TME may restrict NK cell trafficking and spatial engagement with carcinoma cells, while heterogeneous expression of activating ligands and local inhibitory signals may limit effective tumor cell recognition and cytotoxic functionality. Hence, effective NK cell immunotherapy must overcome these two fundamental barriers.

Here, we combined spatial proteomics and multiphoton imaging of live human PDAC tissues with multi-selective (daraxonrasib) and mutant-specific (MRTX1133 and AMG-510) KRAS inhibitors to define how KRAS blockade regulates NK cell trafficking and tumor engagement. We show that KRASi induces tumor-derived expression of IFN-γ-responsive chemokines CXCL10/11 and ULBP4/5 ligands that promote CXCR3-driven NK cell recruitment and NKG2D-mediated PDAC killing. Yet, the combination fails to control PDAC tumors intrinsically resistant to natural cytotoxicity. To promote NK cell mediated tumor killing against tumors resistant to natural cytotoxicity, we developed a camelid nanobody-derived TriKE that targets the PDAC tumor-antigen B7-H3 (CD276). The B7-H3 TriKE incorporates anti-CD16 and anti-B7-H3 single-domain camelid nanobodies with a linker-bound IL-15 moiety, which collectively drives antigen-specific, high-affinity ADCC and sustains survival of activated NK cells. Combining KRASi with our clinical-stage B7-H3 TriKE (GTB-5550) circumvents resistance to natural cytotoxicity and leverages KRASi-induced NK cell recruitment with potent CD16-mediated ADCC and IL-15 survival signaling, resulting in greater NK cell infiltration, enhanced tumor control and prevention of metastases in vivo. A Phase 1a/1b clinical trial evaluating B7-H3 TriKE monotherapy is underway (NCT07541573). Our study provides a rationale for testing KRASi and B7-H3 TriKE combination therapy for patients with PDAC.

## METHODS

### Cell lines and cell culture

Human pancreatic cancer cell lines (HPAC, HPAF-II, MIA-PaCa-2, PANC-1, AsPC-1) were all obtained from ATCC, which performs authentication by short tandem repeat DNA profiling. All cell lines were maintained in culture for no more than 4 months from receipt or resuscitation from cryopreservation. HPAC cells were cultured in DMEM/F12 50:50 (Corning #10-092CV) supplemented with 10% FBS, hydrocortisone, insulin, transferrin and epidermal growth factor. PANC-1, AsPC-1 and MIA-PaCa-2 were maintained in DMEM with 10% FBS. HPAF-II cells were cultured in EMEM (ATCC #30-2003) with 10% FBS. For human peripheral blood NK (PBNK) cells, peripheral blood mononuclear cells (PBMCs) were isolated by Ficoll (Cytiva) density gradient centrifugation of healthy donor blood obtained from Memorial Blood Center (Minneapolis, MN, USA). NK cells were enriched from PBMC suspensions (StemCell #19055). PBNK cells were cultured in B0 NK cell media^18^ and used within 48 hours for downstream experiments. All media were supplemented with 1% penicillin/streptomycin (Gibco). All cells were maintained at 37°C and 5% CO2.

### Incucyte 2D and 3D real-time killing assays

For 2-dimensional killing assays, PDAC tumor target cells with stable ectopic expression of NucLight Red (Sartorius) fluorescent protein were seeded at approximately 2x10^3^ – 3x10^3^ cells per well in flat-bottom 96-well plates and allowed to adhere overnight. Tumor cells were then treated with KRAS inhibitor (MRTX1133 or AMG510) along with addition of enriched, overnight IL-15-primed (10 ng/mL) human primary NK cells at the indicated effector-to-target ratios with or without B7-H3 TriKE. Plates were imaged every hour for 2D assays and at 3-6 hour intervals for spheroids using the Incucyte Zoom or Incucyte S3 (for 3D assays) Live Cell Imaging System with a 4X objective. Tumor killing was quantified by analyzing the number of live (red) cell counts and performing double-normalization, first to the target only condition for each time point and then to the time_0_ value.

For 3-dimensional killing assays, tumor spheroids were generated by seeding approximately 5x10^3^ - 1x10^4^ NLR expressing tumor cells per well in ultra-low attachment round-bottom plates (Corning #7007) and cultured for 72-96 hours to allow spheroids to form adequately before initiating treatment. Depending on the cell line, Matrigel was added (2.5% v/v) to promote intact spheroid formation. Spheroid size and fluorescence intensity was recorded by Incucyte imaging, and 3D killing was quantified using Incucyte spheroid analysis software module (Sartorius) for indicated metrics followed by double-normalization as described above for 2D assays. Experiments were performed in biological replicates (i.e. NK donors) per target cell line and reproduced in multiple target lines.

### Organoid assays

Primary human PDAC organoids were obtained from ATCC (PDM-36) and cultured according to an established protocol^19^. For KRASi and co-culture killing assays, organoids were seeded at 5x10^3^ cells per well in a 96 well flat bottom ULA plate (Corning #3474). Organoids were allowed to form for 2-4 days prior to initiation of treatment with KRASi, NK cells and B7-H3 TriKE. NK cells were added at 4:1 E:T ratio, unless specified otherwise in figure legends. Organoids were imaged and counted daily for the duration of the experiment.

### Flow cytometry with surface and intracellular staining

Single-cell suspensions were stained with Live/Dead NIR fixable viability dye (Thermo # L10119) followed by Fc receptor blockade (Human TruStain Fcx and Mouse Fc block, Biolegend), if necessary. For surface staining, cells were incubated with fluorophore-conjugated antibodies for 20-30 minutes at 4°C in the dark. For intracellular staining after fixing, cells were permeabilized using the Thermo FoxP3 transcription factor kit (ThermoFisher Scientific #00-5523-00) or BD Cytofix/Cytoperm (BD #554714) prior to staining with antibodies against IFN-γ, TNF-α, Granzyme B, and Ki-67. Data was acquired on a BD Symphony 5-laser cytometer and analyzed with FlowJo v10. Appropriate compensation was performed using BD CompPlus Beads (BD #560497), and fluorescence thresholds were established using FMO or isotype control. Antibodies detailed are provided in Supplemental Table 1.

### Quantitative real-time PCR

Total RNA was extracted using the RNeasy kit (Qiagen), quantified and treated with DNase I (Invitrogen). cDNA was synthesized using the High-Capacity cDNA Reverse Transcription Kit (ThermoFisher Scientific #4368814) and qPCR was performed using SYBR-Green reagent (Applied Biosystems #A25742). Primer sequences are listed in Supplemental Table 2.

### Human cytokine array

Cytokine array was performed using the Human XL Cytokine Array kit (R&D) according to the manufacturer’s instructions. PDAC cells were cultured in 6 well plates with 1 mL of low serum (0.5% FBS) medium and treated with DMSO (vehicle) or KRASi for the indicated duration. Conditioned media was collected from PDAC cells, centrifuged to remove cellular debris and 900 μL was utilized in the cytokine array. The membrane was imaged via HRP-based detection and pixel intensity was quantified by densitometry using BioRad Image Lab software. Relative pixel intensity was calculated as the ratio of KRASi over vehicle values.

### Multiplexed Ion Beam Imaging

Imaging was performed on the MIBIscope System, a multiplexed Ion Beam Imaging (MIBI) – time of flight (TOF) imaging platform that permits simultaneous measurement of biomolecules (e.g. proteins) on a single section as we recently described^20^. Tissue sections (5 μm thick) were cut from FFPE tissue blocks using a microtome and mounted on salinized-gold slides. Metal-conjugated primary antibodies were purchased from IonPath. Tissue staining was performed according to the procedure described by Keren et al.^21^. MIBI images were analyzed in QuPath and FIJI as we previously described^20^.

### Immunohistochemistry

Tumors were formalin-fixed, paraffin-embedded, and sectioned at 5 micron thickness. After deparaffinization and antigen retrieval (citrate buffer pH 6.0 or EDTA pH 9.0 as per antibody manufacturer protocol), endogenous peroxidase activity was quenched, and sections were blocked in protein block prior to incubation with primary antibodies against CD56, pan-cytokeratin, CD45, Granzyme B, and cleaved-caspase 3. Staining was developed using specie-specific detection kits (Dako Mouse or Rabbit Invision or Biocare Rat Probe/Polymer) with 3,3’-diaminobenzidine (DAB) as the chromogen and hematoxylin as a counterstain. For all pathology analysis, digital whole slide images were prepared from the H&E-stained sections with a slide scanner (EasyScan, Motic) and evaluated by a board-certified veterinary pathologist (DMS). For enumeration of immunopositive cells and all other measurements, stained slides were evaluated using the QuPath-v7 or HALO image analysis platform (Indica Labs) with internally developed image analysis templates and the Multiplex IHC plugin. As necessary, tumorous regions and peritumoral stroma were manually annotated.

### 3D collagen matrix platform

Three-dimensional collagen matrices were used to model the PDAC stromal microenvironment and evaluate NK cell migration and NK-tumor interactions, as established^22^. Rat tail collagen I (Corning) was neutralized 1:1 on ice with 100 mM HEPES in 2X PBS and mixed with 1X PBS, or media containing tumor cells for embedding tumor cells into the collagen matrix as we have previously described^23–25^. The gel matrix was allowed to polymerize at 25°C for 20 mins followed by 37°C for at least 4 hours. For migration assays, 0.5-1x10^6^ NK cells were overlaid on individual gels in 100-150 μL of media for 1-3 hours to allow infiltration into the gel. Excess cell suspension was then removed. Gels were then gently rinsed twice with PBS, and transferred to a 35 mm dish for imaging using a custom multiphoton microscope (described below). Time-lapse images were acquired for 1-2 hours across a 100-125 μm z-stack in 5 μm *z*-increments, with 60 second iterations. Gels were maintained in Leibovitz’s L-15 Medium (Gibco) containing 10% FBS and 1% Penicillin/Streptomycin (Gibco) on a 37°C plate warmer during imaging.

### Multiphoton Laser-Scanning Microscopy

For live cell imaging, Multiphoton Laser-Scanning Microscopy (MPLSM) was employed to simultaneously generate multiphoton excitation (MPE) of fluorescence (for fluorescent proteins or endogenous fluorophores) and second harmonic generation (SHG) for collagen. Imaging was performed on the Provenzano lab’s custom-built MPLSM systems (Prairie Technologies / Bruker) ^23,24,26^ ^27^. The first MPLSM system is equipped with a Mai Tai Ti:Sapphire laser (Spectra-Physics) that produces 100 fs pulse widths at an 80 MHz repetition rate to simultaneously generate MPE and SHG, with 20-60X objectives, and four-channel detection where emission is detected in the blue, green, red and far-red channels though bandpass filters at either 440/20, 460/50, 525/50, 525/70, 595/50, 605/70, and 690/50 with either four-channel detections with multi-Alkali (Hamamatsu) and GaAsP (Hamamatsu model 7422PA-40) PMTs. The second MPLSM system is equipped with an Insight X3 laser that produces 100 fs pulses across a wide 680-1300 nm tuning range (with dual output 1045 nm fixed wavelength), wide imaging field (up to 1.4x1.4mm). It contains ultrafast resonant and ETL scanning, and four-channel detection with GaAsP filters. Both systems are controlled with PrarieView software.

### 3D cell motility and morphological analysis

Time-lapse z-stack images were analyzed in ImageJ (Trackmate) or using with custom Python code. NK cells were segmented with Cellpose-SAM and tracked with LapTrack, and a persistent random walk model (PRWM) was fitted to each track to calculate motility and 3D speed, as previously described^28,29^. For analysis of single-cell morphology and cellular dynamics, CellPose^30^ was utilized to segment individual cells in 2D-planes for the entire z-stack across all the time-iterations and determine individual cellular phenotype metrics. Additional descriptions of 3D motility and associated single-cell phenotype analyses are provided in the Supplemental Information.

### Ex vivo live tumor slice MPLSM imaging and analysis

Ex vivo live tumor specimens were sliced, cultured and imaged as described in a previously established protocol^26^. Approximately 5x10^5^ - 7.5x10^5^ PBNK cells were overlaid on the tumor slice on a collagen insert for 2-3 hours prior to imaging. Three-dimensional multiphoton time-lapse images of human pancreatic ductal adenocarcinoma slices treated with DMSO + IL-15, DMSO + TriKE, or KRAS inhibitor + TriKE were analyzed using custom Python scripts. Tumor fluorescence, NK-cell fluorescence, and collagen second-harmonic generation (SHG) channels were calibrated at 2.194 µm per pixel laterally and 5 µm between optical sections. Tumor and collagen reference masks were generated from the first timepoint using Gaussian smoothing, percentile-based thresholding, and morphological filtering. NK cells were detected independently at each timepoint, and intensity-weighted centroids were linked using three-dimensional nearest-neighbor assignment with a maximum linking distance of 25 µm and allowance for one missing frame. Tracks containing at least four detections were retained.

Collagen context was classified using the SHG-positive fraction within nominal 75 × 75 µm regions of interest (ROIs). Movie-specific Otsu thresholding was utilized to distinguish denser from looser collagen. NK-centered ROIs included the centroid *z* section and one adjacent section on either side. Detections within 8 μm of the tumor mask were classified as tumor-engaged. Remaining detections were assigned to denser or looser-collagen in non-carcinoma cell regions. Localization and track occupancy were expressed as percentages of detections per frame and per track, respectively. Regional speed was calculated from three-dimensional displacement per frame and averaged within each track and region. Confinement ratio was defined as net displacement divided by cumulative path length. Values were exported for GraphPad Prism and summarized as mean ± SEM with non-parametric statistical testing. Frames and tracks represented subsamples of one movie per condition.

### Mouse studies

All animal procedures were approved by the University of Minnesota Institutional Animal Care and Use Committee (IACUC Protocol# 2407-42242A, P.P. Provenzano) and performed in accordance with institutional guidelines. For orthotopic models, 8-10 week-old NOD.Cg-Prkdc^scid^ IL2rg^tm1Wjl^/SzJ mice (NSG, Jackson Labs) were implanted with 1x10^6^ PDAC cells in a 50 µL 1:1 mixture of PBS and Matrigel (Corning #356234), as previously described^31^. Mice were randomized to treatment groups when tumors reached a minimum of 5 mm in the largest dimension. KRAS inhibitor (MRTX1133) was administered by intraperitoneal (i.p.) injection at the indicated dose and frequency in a formulation of 10% Sulfobutylether-β-Cyclodextrin (SBE-β-CD, MedChem Express) in a 50 mM pH5 citrate buffer. IL-15 (0.5 µg/mouse) and the B7-H3 TriKE (50 µg/mouse) were administered i.p in PBS. Tumor growth was monitored by bioluminescent imaging (Revvity) or MRI (Aspect T5). Mice were euthanized at protocol-defined endpoints or when humane criteria were reached, including ≥20% weight loss, signs of morbidity (lethargy or inactivity), or ≥2000mm^3^ tumor volume or ≥20mm largest dimension.

### Tumor digestion

Orthotopic tumors were harvested, weighed and digested in 5 mL of RPMI-1640 media with 1% FBS, 2 mg/mL collagenase (Sigma), and 50 µg/mL DNase I (Sigma) with manual mincing at 37°C for 20-30 minutes. Digestion was quenched by adding FBS to a final concentration of 10%. Resulting single-cell suspensions were strained through a 70 micron mesh filter, washed once with ice-cold PBS and resuspended in flow staining buffer. Cells were counted, stained with fluorophore conjugated antibodies, fixed with 2% paraformaldehyde and analyzed on the cytometer.

### Pharmaceutical compounds

MRTX1133 (CAS: 2621928-55-8), AMG-510 (CAS: 2296729-00-3) and daraxonrasib (CAS: 2765081-21-6) were purchased from Med Chem Express.

### Single-cell RNA sequencing

Secondary analysis of published single-cell RNA sequencing (scRNA-seq) data^32^ was performed. Data was obtained as Seurat objects. Downstream analyses were performed in Seurat v5 and included filtering cells by gene count (nFeatures>500 and <6500), UMI count (nCount>300 and <20000), and mitochondrial transcript percentage (<10%), followed by normalizing and scaling with SCTransform(), dimensionality reduction (PCA), clustering (FindClusters()), and differential expression. Cell identities were assigned using canonical marker genes consistent with primary analysis. NK cell scores and signatures were obtained from a prior study^33^. CellChat cell-cell interaction analysis is described in the Supplemental Information.

### Bulk RNA sequencing

Total RNA was isolated from cell lines (HPAC, MIA-PaCa-2, PANC-1, HPAF-II) in n=4 biological replicates per cell line using the RNeasy kit (Qiagen) according to the manufacturer’s instructions. RNA integrity was assessed and samples with RIN>7 were used for library preparation with (poly(A) enrichment / rRNA depletion). All libraries were pooled and sequenced on an Aviti Cloudbreak High paired-end 150 base-pair run. A subsample of 10,000 reads or read pairs were sampled from each sample’s reads. This subsample of 10,000 reads was searched for contamination from ribosomal RNA using a representative rRNA sequence list from the SILVA database release 138. Quality control, data alignment, and gene quantification were analyzed using the CHURP pipeline^34^ at the University of Minnesota Supercomputing Institute (MSI). FASTQ paired-end reads across 32 samples (averaging 37.7 million total reads per sample) were trimmed using Trimmomatic (v0.33), enabled with the optional “-q” option for 3 bp sliding-window trimming from the 3’ end, requiring a minimum quality score of Q30. Quality control on raw sequence data for each sample was performed with FastQC. Read mapping was performed via HISAT2 (v2.1.0)^35^ using the human reference genome (GRCh38) with the annotation file GRCh38.109.gtf. Gene quantification was completed via featureCounts to generate raw read counts. Differentially expressed genes were identified using edgeR based on raw read counts. Genes with an FDR-corrected P<0.05 were considered significant. Gene set enrichment analyses were performed using GSEA^36^ and clusterProfiler in R with Hallmarks, Biocarta, GO and Reactome gene sets available from MSigDB^37^.

### Quantification and statistical analysis

The majority of data were graphed and analyzed using GraphPad Prism 11. Other data were graphed and analyzed in R and Python. Shapiro-Wilk test was performed to evaluate normality of distribution and Bartlett’s test was used to evaluate equality of variances across samples/groups. For data with normal-distribution, unpaired Welch’s t-test was used to compare two groups, and ordinary (equal variance) or Welch’s (unequal variances) one-way ANOVA or two-way ANOVA with post-hoc testing for >2 groups. Repeated measures testing was performed when appropriate. Non-normally distributed data were analyzed using non-parametric Mann-Whitney or Wilcoxon-signed rank test (2 groups) or Kruskal-Wallis test (>2 groups) with post-hoc testing for multiple comparisons. P<0.05 was considered statistically significant. Multiple comparison testing is specified in the figure legends.

## RESULTS

### NK cell infiltration is beneficial for survival but tumor cell engagement is hindered by the PDAC microenvironment

To assess whether NK cells impact tumor control and PDAC patient survival, we performed a deconvolution analysis of bulk RNA-sequencing data from 179 patients from The Cancer Genome Atlas^38^ (TCGA) using quanTIseq^39^. Patients with higher numbers of intratumoral NK cells had prolonged overall median survival and progression-free survival compared to patients with lower numbers of intratumoral NK cells (**Figure 1A**). Interestingly, although modest, KRAS mutant tumors had fewer numbers of NK cells compared to KRAS wild-type tumors (**Figure 1B**). Analysis of human PDAC specimens demonstrated a high level of fibrosis by Trichrome staining and a scarcity of cytotoxic Granzyme B-positive immune cells (**Figure 1C**). To evaluate NK cell populations further, we performed spatial proteomics using Multiplexed Ion Beam Imaging (MIBI) on primary human PDAC biopsies from 11 patients using a curated panel of antibodies^40^ (**Figure 1D, Supplemental Figure 1A** and **Supplemental Figure 1B**). Analysis of NK and CD8^+^ T cells surprisingly revealed significantly more NK cells (CD45^+^ CD56^+^) in human PDAC, with NK cells outnumbering CD8^+^ T cells by more than 2-fold (**Figure 1E**). However, more than 75% of the intratumoral NK cells were trapped in the stroma, while a relatively smaller fraction of NK cells was localized adjacent to the carcinoma cells (**Figure 1F, G**). Indeed, even in samples with a higher abundance of NK cells (**Figure 1F**, right) these cells remain predominantly in the stroma. In congruence, when classifying based on distance from the carcinoma cells, the vast majority of intratumoral NK cells (∼70%) were localized more than 20 μm away from the carcinoma cells, highlighting the lack of adequate tumor cell engagement and the sequestration of NK cells in the PDAC stroma (**Figure 1F, G)**.

**FIGURE 1.**
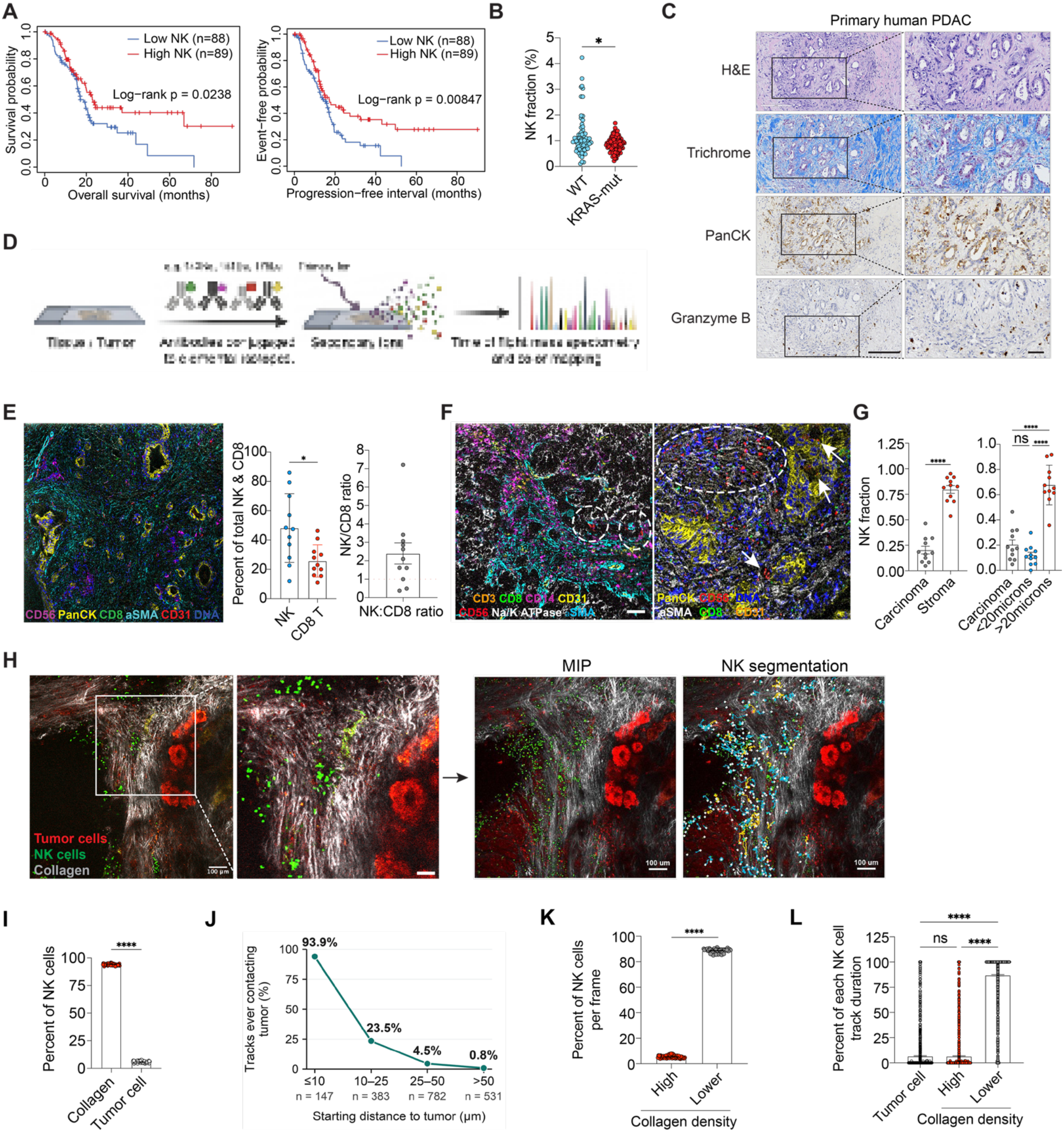
NK cell infiltration in PDAC is beneficial but the stroma limits engagement with tumor cells. (**A**) Kaplan-Meier curves comparing survival of PDAC patients in the TCGA PanCancer Altas with high versus low (by median) NK cell abundance quantified by quanTIseq deconvolution of bulk-RNAseq data. (**B**) Comparison of NK abundance in PDAC tumors with wild-type or mutant KRAS. NK abundance was determined by quanTIseq analysis of TCGA PanCancer PDAC RNA-seq data as in (A). P value by Welch’s t-test. (**C**) Histology stains and IHC images of primary PDAC tissue. Scale bar: 200μm and 60μm (magnified, right). (**D**) Schematic of multiplexed ion-beam imaging (MIBI) technique utilized in (E-G). (**E-G**) Representative MIBI images, quantification of NK and CD8 T cell abundance, and NK localization in primary PDAC tumor tissue. Scale bar: 100μm. P value by Welch’s t-test or ordinary one-way ANOVA with Tukey’s post-hoc. ****P<0.0001, *P=0.0121. (**H**) Representative time-lapse z-stack image, maximum-intensity projection (MIP), NK segmentation overlay of an ex vivo live PDAC tumor slice co-cultured with PBNK cells (green) captured by MPLSM. Scale bar: 100μm and 50μm (magnified). (**I**) Quantification of NK localization in tumor slice based on segmentation and analysis shown in (H). P value by Mann-Whitney test. ****P<0.0001. (**J**) Percentage of NK cell tracks contacting tumor cell regions compared according to starting distance from the tumor mask boundary from analysis of MPLSM time-lapse imaging of tumor slices shown in (H). NK cells within <10 microns from tumor cells are successfully defined as tumor-engaged by our analysis algorithm, whereas greater distances result in fewer non-engaging NK cells. (**K**) Percent of NK cells per frame localized in higher versus lower density collagen/SHG regions by MPLSM. P value by Mann-Whitney t-test. (**L**) Percent of observed track time for each NK cell localized with tumor cells, or higher or lower density collagen. P value by Kruskal-Wallis test with post hoc Dunn’s. All data are presented as mean ± SEM. *P<0.05, **P<0.01, ***P<0.001 and ****P<0.0001

To define the spatiotemporal dynamics, we performed non-linear optical imaging with combined multiphoton excitation (MPE) of fluorescence for NK cells with fluorescent cell dyes and second harmonic generation (SHG) for collagen in live human tumor slices from PDAC tumor biopsies (**Figure 1H** and **Supplemental Figure 1D**). Using this multiphoton-laser laser-scanning microscopy (MPLSM) platform with mathematical analysis and modeling of data, we found that NK cells were predominantly localized outside the carcinoma-rich regions and instead, were found within collagen-rich stromal regions (**Figure 1I**). Across the time series, 94.1% of detected NK cell tracks remained in stromal regions, whereas only 5.9% were tumor-engaged (defined as being within an 8 μm distance threshold between cells) (**Supplemental Figure 1E**). Furthermore, we quantified carcinoma cell region engagement based on the starting distance between NK cells and carcinoma cells (**Figure 1J**). We found robust NK cell and carcinoma cell interactions (93.9% of tracks) when the NK cells started 10 μm or less from the carcinoma region mask. However, interestingly, a starting distance of greater than 10 μm dramatically diminished the number of NK cell tracks that contacted tumor cells, with 23.6% track engagement observed between 10 μm to 25 μm, and 4.5% at a 25 μm to 50μm distance. Tumor cell engagement was virtually negligible (0.8% of tracks) for a starting distance of more than 50μm, indicating that NK cells are spatially restricted in the complex PDAC TME. When collagen was further classified by SHG-positive fraction, the highest density collagen regions by Otsu thresholding represented 15.9% of the analyzed collagen regions of interest. Less dense, but nonetheless robust collagen represented 84.1% (**Supplemental Figure 1F**). Spatiotemporal analysis found that NK cells were located most frequently (88.5% of all NK cell detections per frame) in the lower density collagen region compared to the highest density collagen regions (5.5% of all NK detections per frame), suggesting extreme exclusion from high density collagen (**Figure 1K**). Likewise, track occupancy time showed a similar pattern, with NK cells spending 86.9% of their observed track time in average density collagen versus 6.5% in higher density collagen. Only 6.6% of NK cell track time was observed in tumor-cell engaged positions (**Figure 1L**). Together, these data indicate that NK cells become trapped in the stromal compartment with limited tumor engagement.

### KRAS inhibition improves response to NK cell natural cytotoxicity

To investigate the baseline ability of NK cells to kill PDAC cells, we performed real-time killing assays using the Incucyte Live Cell imaging system where tumor cells were co-cultured with IL-15-primed primary human peripheral blood NK cells (PBNKs) at different effector-to-target (E:T) ratios for 5 days. (**Supplemental Figure 2A-C)**. Higher E:T ratios resulted in increased tumor cell killing but did not result in complete tumor cell clearance, with MIA-PaCa-2 co-culture assays demonstrating loss of growth control towards the end of the assay. This prompted us to evaluate whether combination therapy with KRAS inhibition can enhance and sustain NK cell effector function against PDAC cells.

We accordingly performed real-time killing assays using PDAC cells co-cultured with PBNKs along with KRAS inhibitor treatment. KRASi in HPAF-II cells reduced tumor cell viability in a dose-dependent manner, but the combination of KRASi and PBNKs resulted in superior tumor cell killing across 0.1 µM, 1 µM, and 5 µM concentrations of KRASi (**Figure 2A**). Similarly, for MIA-PaCa-2 and PANC-1 cells, the combination condition consistently outperformed either monotherapy, resulting in maximum tumor cell killing at assay endpoints (**Figure 2B and 2C**). To rule out any direct off-target effect of KRASi on NK cells, we evaluated NK cell proliferation in a CellTrace Violet dilution assay. As expected, IL-15 significantly increased NK cell proliferation, which was unaffected by KRASi treatment (**Supplemental Figure 2D**). Together, these data indicate that KRAS inhibition enhances NK cell natural cytotoxicity against PDAC cells, although the magnitude of sensitization varies by tumor model.

**FIGURE 2.**
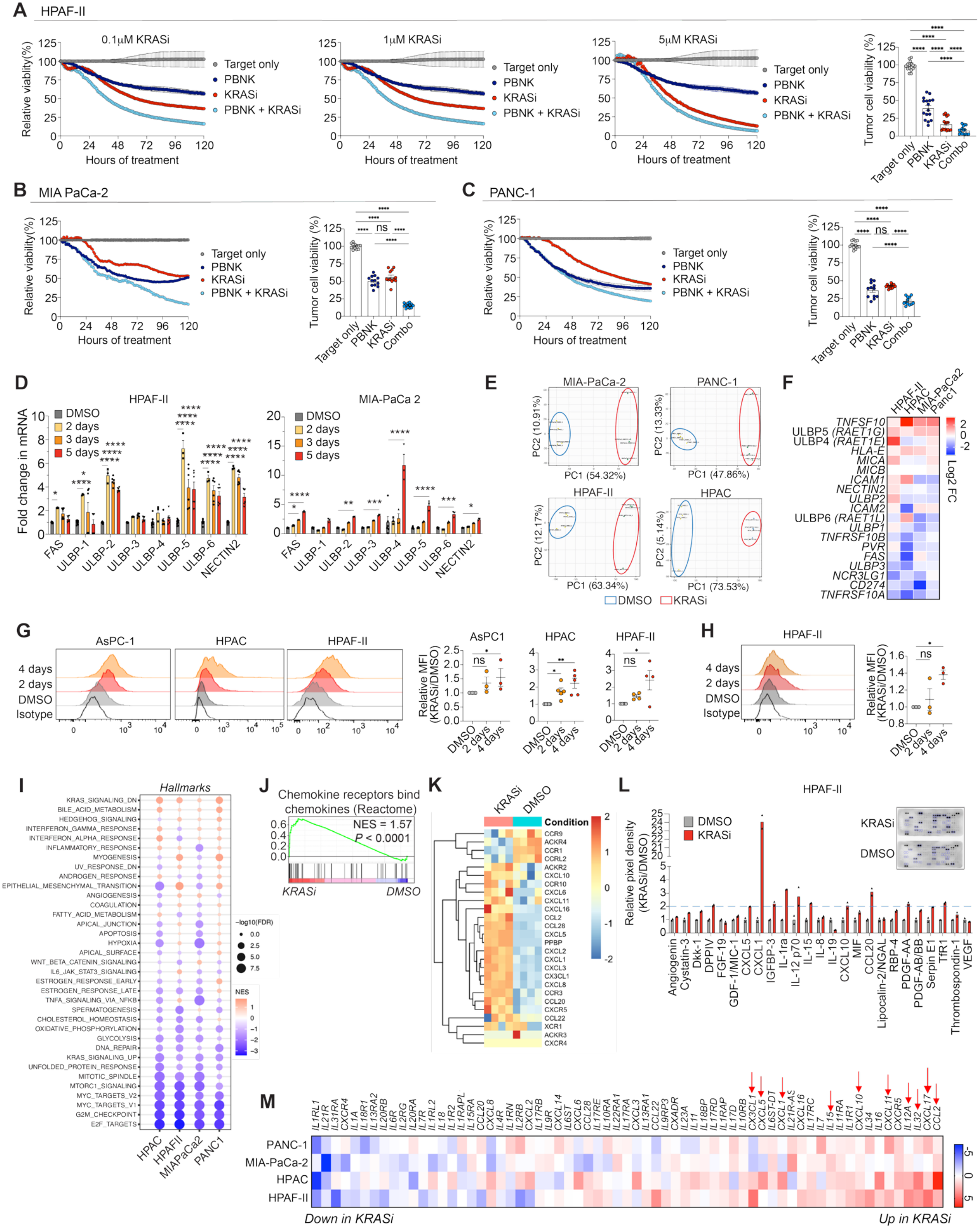
KRAS inhibition reprograms and sensitizes PDAC cells to NK cell natural cytotoxicity. (**A**) Incucyte real-time killing assays with HPAF-II PDAC cells and PBNK (2:1 E:T ratio) in combination with three different concentrations of KRASi (MRTX1133). On right, bar graph depicting endpoint viability of target cells at 5 days with 1μM KRASi combination. Bar graph shows data from four PBNK donors (n=4 biological replicates). Killing curves show one representative donor. (**B-C**) Incucyte real-time killing assays and endpoint viability at 5 days for MIA-PaCa-2 (B) and PANC-1 (C) cells co-cultured with PBNK and treated with KRASi (AMG-510 or MRTX1133, 1μM). Bar graph shows data from three PBNK donors (n=3 biological replicates). Killing curves show one representative donor. (**D**) qRT-PCR of PDAC cells treated with DMSO (vehicle) or KRASi (AMG-510 or MRTX1133, 1μM) for indicated duration. (**E**) Principal component analysis plots comparing transcriptome of DMSO (vehicle) and KRASi treated PDAC cells assessed by RNA-sequencing (n=4 biological replicates per cell line). (**F**) Heatmap depicting fold-change (Log2) of NK cell ligands on PDAC cell lines treated with KRASi versus DMSO (vehicle) by RNA-sequencing analysis shown in (E). (**G**) Flow histograms and scatter plots of ULBP2/5/6 expression on PDAC cells treated with KRASi (MRTX1133, 1μM) for indicated duration. Each data point represents a biological replicate (n≥3 per cell line). (**H**) As in (G) but with daraxonrasib (1μM) treatment (n=3 biological replicates). (**I-K**) Dot plot of Hallmarks gene-set enrichment (I), enrichment plot of Reactome chemokine gene signature (J) and heatmap of individual genes in the Reactome chemokine signature enrichment shown in (K) in KRASi versus DMSO (vehicle) treated PDAC cells by RNA-sequencing. (**L**) Relative expression of secreted molecules detected in a cytokine array of 104 cytokines on HPAF-II cells treated with KRASi (MRTX1133, 1μM) or DMSO (vehicle) for 4 days (n=1, with two technical replicates). (**M**) Heatmap depicting fold-change (Log2) of all differentially-expressed cytokines in PDAC cells upon KRASi treatment by RNA-sequencing in (E). Red arrows indicate genes of interest. All data are presented as mean ± SEM. *P<0.05, **P<0.01, ***P<0.001 and ****P<0.0001

### KRAS inhibition upregulates NKG2D ligand expression and alters the secretome of PDAC cells

Next, we sought to determine the mechanism by which KRAS inhibition increases susceptibility of PDAC cells to NK cell cytotoxicity. NK cells rely on a complex array of activating cell surface receptors to identify and eliminate malignant cells via natural cytotoxicity. These include natural killer group 2 member D (NKG2D) and DNAX accessory molecule-1 (DNAM-1), which are potent activating receptors that trigger immune responses upon binding to stress-induced ligands on tumor cells. In addition, TRAIL and FAS-ligand can induce direct target cell apoptosis via death receptor signaling. Hence, we performed qRT-PCR to survey the expression of relevant natural cytotoxicity ligands on tumor cells, including FAS, DNAM-1 ligands, and NKG2D ligands upon KRASi treatment. In HPAF-II and MIA PaCa-2 cells, KRAS inhibition increased expression of several activating and death-associated ligands, including multiple UL16-binding protein (ULBP) family members, NECTIN2, and FAS (**Figure 2D**). Of these, we observed a consistent upregulation of ULBP expression upon KRASi across all four cell lines tested (**Supplemental Figure 2E**). To comprehensively evaluate the impact of KRAS inhibition, we performed RNA-sequencing on 4 different PDAC cell lines after 3 days of KRASi treatment. Principal component analysis showed clear separation of vehicle and KRASi conditions in each PDAC line (**Figure 2E**). Consistent with qRT-PCR findings, analysis of genes associated with NK cell interactions revealed an increase in transcripts encoding immune-recognition surface molecules including *TNFSF10, ICAM1, NECTIN2, RAET1E* (encodes ULBP4)*, RAET1G* (encodes ULBP5)*, MICA* and *MICB* (**Figure 2F**). Surface protein expression of ULBP2/5/6 was increased on PDAC cell lines after treatment with KRAS inhibitors MRTX1133 (**Figure 2G**) and daraxonrasib (**Figure 2H**), in line with the upregulation of transcript levels. Collectively, these data demonstrate a KRASi-induced shift in key carcinoma-NK cell interaction mediators that render PDAC cells more susceptible to NK cell cytotoxicity.

Further analysis of our RNA-seq dataset revealed that KRAS inhibition induces a broader inflammatory transcriptional state. Hallmark gene-set enrichment analysis (GSEA) demonstrated suppression of proliferative KRAS-associated programs together with enrichment of interferon, inflammatory response, IL-6-JAK-STAT3, hypoxia, epithelial-mesenchymal transition, and angiogenesis signatures (**Figure 2I**). We corroborated our findings through secondary analysis of publicly-available, published RNA-seq data^41^ on HPAC and AsPC-1 xenografts treated with KRAS inhibitors. This secondary analysis revealed a similar pattern of pathway enrichment (**Supplemental Figures 2F**), along with an upregulation in transcripts encoding immune cell interaction molecules (**Supplemental Figure 2G**). In our dataset (**Figure 2J**) and AsPC-1 xenografts (**Supplemental Figures 2F**, right), we further identified enrichment of chemokine signaling in KRASi-treated cells. Leading-edge analysis indicated increased expression of multiple chemokines known to attract NK cells including the CXCR3-ligands *CXCL10* and *CXCL11*, as well as *CX3CL1*, *CXCL16* and *CCL20* across KRASi-treated samples (**Figure 2K**). In congruence, cytokine array analysis of conditioned media from KRASi treated HPAF-II cells demonstrated an increase in several secreted cytokines and chemokines from PDAC cells following KRAS inhibition. These included IL-15, which is known to stimulate NK cells^42,43^, and CXCL10, both of which were also upregulated in our RNAseq dataset (**Figure 2L**). These findings suggest that KRAS inhibition in PDAC cells may promote NK cell tumor recognition, activation, and recruitment by altering expression of key activating receptor ligands, cytokines and chemokines.

### KRAS inhibition increases NK cell motility and recruitment in a CXCR3-dependent manner

To directly determine the impact of KRAS inhibition on NK cell recruitment, we utilized a 3-dimensional (3D) collagen matrix system developed by our group for analysis of immune cell migration^23,24^. A collagen concentration of 3 mg/mL was selected to mimic a fibrous network and provide a barrier to passive NK cell migration without impeding response to biochemical stimuli, such as exogenous IL-15, which is known to stimulate NK cells^42,44–46^ (**Supplemental Figure 3A**). Using this collagen matrix platform^22^, we imaged NK cells and tracked individual cell motion in 4D (*x*, *y*, *z*, and time). We calculated several single-cell behavioral and morphological metrics, and applied the persistent random-walk model to generate a motility coefficient as previously described^28^. IL-15 stimulated NK cell motility in a dose dependent manner (**Supplemental Figure 3B**), validating our quantification metrics. Furthermore, IL-15 reduced the arrest coefficient of NK cells and shifted NK cells towards an elongated-and-fast phenotype from a round-and-slow phenotype, which was accompanied by an overall increase in cell area in both tumor-free and tumor cell-containing 3D collagen matrices (**Supplemental Figure 3C-3E**).

**FIGURE 3.**
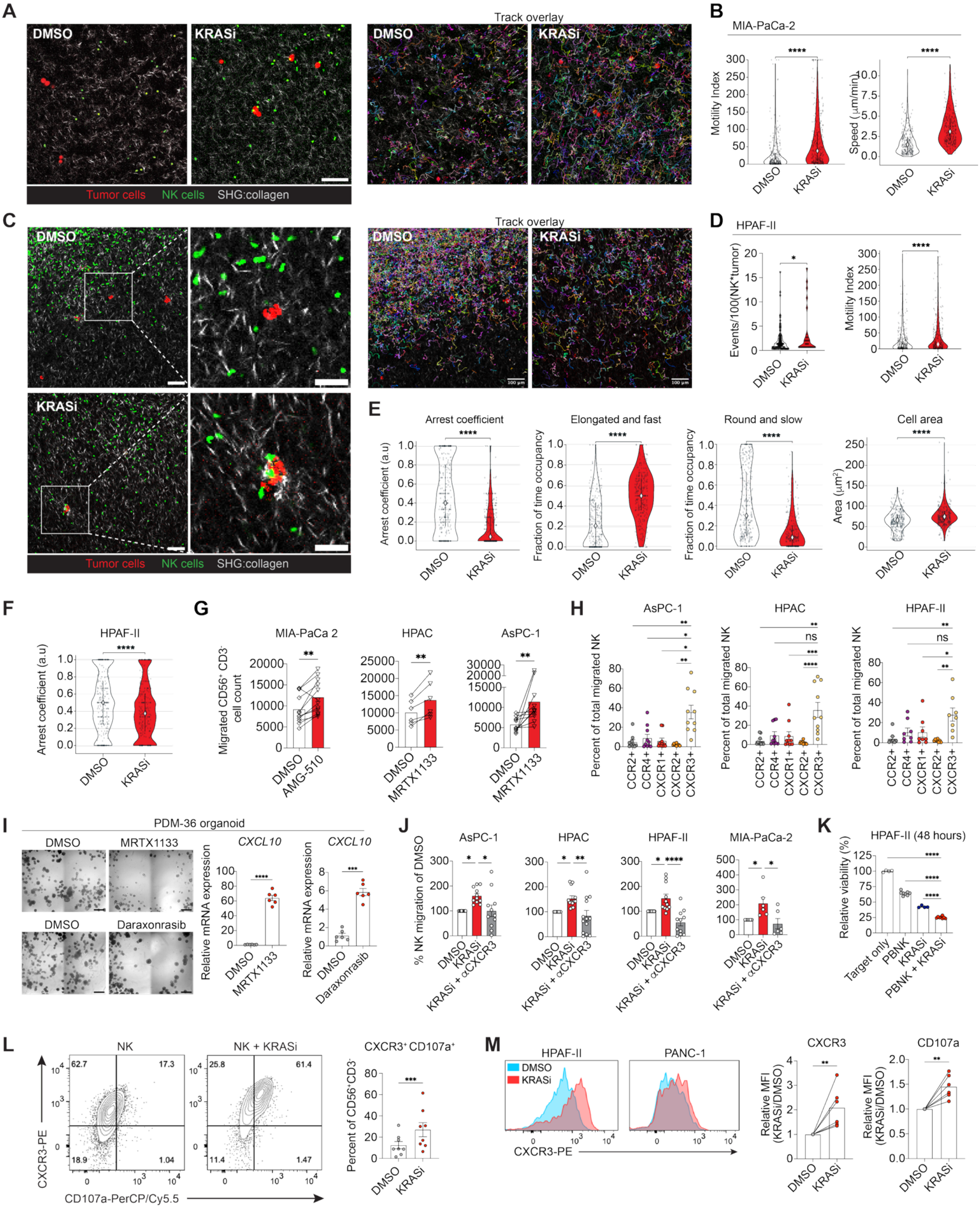
KRAS inhibition alters chemokine secretion from PDAC cells and promotes NK cell motility and migration in a CXCR3-dependent manner. (**A**) Representative images (left) with track overlay (right) from multiphoton time-lapse imaging of NK cells and MIA-PaCa-2 cells in a collagen matrix treated with DMSO or KRASi (AMG-510, 1μM). Scale bar: 100μm. (B) NK cell motility index and migration speed from time-lapse imaging represented in (A). n=2 biological replicates. **(C)** Representative images and magnified view (left) with track overlay (right) from multiphoton time-lapse imaging of NK cells with HPAF-II PDAC cells in a collagen matrix treated with DMSO (vehicle) or KRASi (MRTX1133, 1μM). Scale bar: 100μm and 50μm (magnified view). (**D**) Number of NK-tumor engagement events and motility index of NK cells from analysis of images represented in (C). n=3 biological replicates. (**E**) MPLSM-based analysis of single cell morphological and migration metrics for NK cells co-cultured with DMSO or KRASi (AMG-510, 1μM, 48 hours) treated MIA-PaCa-2 cells in collagen matrices, represented in (A). n=2 biological replicates. (**F**) Arrest coefficient of NK cells co-cultured with DMSO or KRASi (MRTX1133, 1μM, 48 hours) treated HPAF-II cells in a collagen matrix, depicted in (C). n=3 biological replicates. (**G**) Transwell migration of NK cells towards indicated tumor cell lines treated with DMSO (vehicle) or KRASi (AMG-510 or MRTX1133, 1μM). Each data point represents one PBNK donor corresponding to a biological replicate. (**H**) Percentage of all NK cells that migrated towards PDAC cells in a Transwell assay, which express the indicated chemokine receptor. Each data point represents one NK donor corresponding to a biological replicate. (**I**) Representative organoid images and qRT-PCR fold change in transcript level of *CXCL10* in PDM-36 PDAC organoids treated with DMSO (vehicle), MRTX1133 (1μM) or daraxonrasib (1μM) for 5 days (n=3 biological replicates for MRTX1133, n=2 for daraxonrasib) (**J**) Transwell migration of NK cells towards PDAC cell lines upon treatment with KRASi (AMG-510 or MRTX1133, 1μM) and CXCR3 (5μg/mL) blockade. Data is normalized to DMSO. Each paired data point represents one PBNK donor corresponding to a biological replicate. (**K**) Relative viability of HPAF-II cells after 48 hours of indicated PBNK co-culture and KRASi (MRTX1133, 1μM) treatment. Data from 2 PBNK donors (n=2 biological replicates). (**L**) Representative contour plot (left) and percent of CXCR3 and CD107a double-positive PBNK cells after co-culture with PDAC cells and treatment with DMSO (vehicle) or KRASi (AMG-510 or MRTX1133, 1μM) for 5 days. Data is from 2 PBNK donors for 4 PDAC cell lines. (**M**) Representative histogram of CXCR3 expression (left) and quantification of CXCR3 and CD107a surface expression on PBNK cells co-cultured with PDAC cells as in (L). All data are presented as mean ± SEM. *P<0.05, **P<0.01, ***P<0.001 and ****P<0.0001

When co-cultured with KRASi-treated tumor cells embedded in the collagen matrix, NK cell motility and migration speed was significantly higher compared to vehicle controls (**Figure 3A** and **3B**). In addition, more tumor cell engagement events between NK cells and the HPAF-II cells were observed in the 3D matrices upon KRASi treatment **(Figure 3C** and **3D)**. In the presence of KRASi-treated MIA-PaCa2 or HPAF-II cells, NK cells also displayed a significantly lower arrest coefficient, maintained an elongated-and-fast phenotype rather than round-and-slow, and had a higher cell area, all indicative of an active phenotype^47–49^ (**Figure 3E, 3F** and **Supplemental Figure 3F**). The results from our 3D migration analysis were supported by Transwell assays, which demonstrated increased migration of NK cells towards tumor cells treated with KRASi (**Figure 3G** and **Supplemental Figure 3G**). Together, these results suggest that inhibition of KRAS results in higher overall NK cell motility, an activated phenotype, and homing to carcinoma cells.

To determine the chemokine-chemokine receptor signaling axis responsible for driving migration, we analyzed the expression of candidate chemokine receptors identified from our secretome analysis (**Figure 2**) on migrating NK cells using Transwell assays. The majority of NK cells that effectively migrated were CXCR3+, which aligned with our previously observed increase in CXCL10 and CXCL11 levels (**Figure 3H** and **Supplemental Figure 3H**). Notably, *CXCL10* transcript levels were also found to be significantly elevated in human primary PDAC organoids treated with KRAS-G12D inhibitor (MRTX1133) or RAS(ON) inhibitor (daraxonrasib), validating our results in tumor cell lines and reinforcing the potential role of a CXCR3 signaling axis in NK cell recruitment (**Figure 3I**). The CXCR3 ligands (CXCL9, CXCL10 and CXCL11) are IFN-γ-responsive chemokines^50^. Secretion of CXCR3-binding chemokines, particularly CXCL10, has been shown to promote anti-tumor T cell and NK cell responses^50^. Furthermore, in melanoma and lymphoma models, loss of CXCR3 expression on NK cells has been shown to reduce infiltration into tumors, whereas overexpression of CXCL10 increased NK cell recruitment^51^. In line with these prior studies, blocking CXCR3 on NK cells using a neutralizing antibody resulted in loss of KRAS inhibition-induced CXCR3^+^ NK cell migration towards tumor cells (**Figure 3J**). These results were consistent across several tumor cell lines harboring G12D or G12C *KRA*S mutations.

To determine whether CXCR3 expression is associated with enhanced NK cell functionality, we assessed CXCR3 surface protein expression on NK cells after 5 days of co-culture with tumor cells treated with KRASi. As expected, NK cell cytotoxicity was enhanced with KRASi co-treatment, resulting in superior tumor cell killing **(Figure 3K**). When assessing CD107a expression—a marker of degranulation—a significantly higher fraction of CD107^+^CXCR3^+^ NK cells along with higher surface expression of CD107a and CXCR3 was observed on NK cells in the KRASi co-treatment condition across multiple cell lines and NK donors (**Figure 3L** and **3M**). Overall, these findings suggest that KRAS inhibition in tumor cells drives migration and recruitment of NK cells via the CXCR3 signaling axis and that CXCR3^+^ NK cells are at least in part responsible for enhanced tumor cell killing.

### B7-H3-directed NK cell engager therapy promotes NK cell motility, circumvents resistance to natural cytotoxicity and enhances PDAC cell killing

Our data so far demonstrated that KRAS inhibition potentiates NK cell natural cytotoxicity against PDAC cells. However, we also observed that natural cytotoxicity had limitations. Specifically, natural cytotoxicity mediated by NK cells was ineffective in killing HPAC tumor cells at a 2:1 E:T ratio, indicating that some tumors may be less sensitive to natural cytotoxicity (**Figure 4A** and **Supplemental Figure 4A)**. Therefore, we investigated approaches to further enhance NK cell anti-tumor function in combination with KRAS inhibition in our pre-clinical studies. Given that NK cells can perform ADCC, we designed and employed a camelid nanobody-based Tri-Specific Killer Engager (TriKE) that targets the tumor antigen B7-H3 (**Figure 4B)**. B7-H3 (encoded by *CD276*) expression is higher in PDAC compared to the majority of other cancer types (**Supplemental Figure 4B**) and is overexpressed in PDAC compared to normal pancreatic tissue (**Supplemental Figure 4C)**. Furthermore, high B7-H3 expression is associated with poor progression-free survival in patients and immune-suppressive transcriptional programs (**Supplemental Figure 4D** and **4E).** In addition to the B7-H3 binding arm, the TriKE consists of a moiety that binds to the Fc-receptor CD16 on NK cells to trigger ADCC, and a linker-bound IL-15 molecule that promotes survival and proliferation of engaged NK cells^52^. We verified the presence of B7-H3 on the surface of PDAC cell lines and confirmed robust binding of the B7-H3 TriKE (**Supplemental Figures 4F** and **4G**). Importantly, KRAS inhibition did not downregulate B7-H3 on PDAC cells (**Supplemental Figure 4H** and **4I**).

**FIGURE 4.**
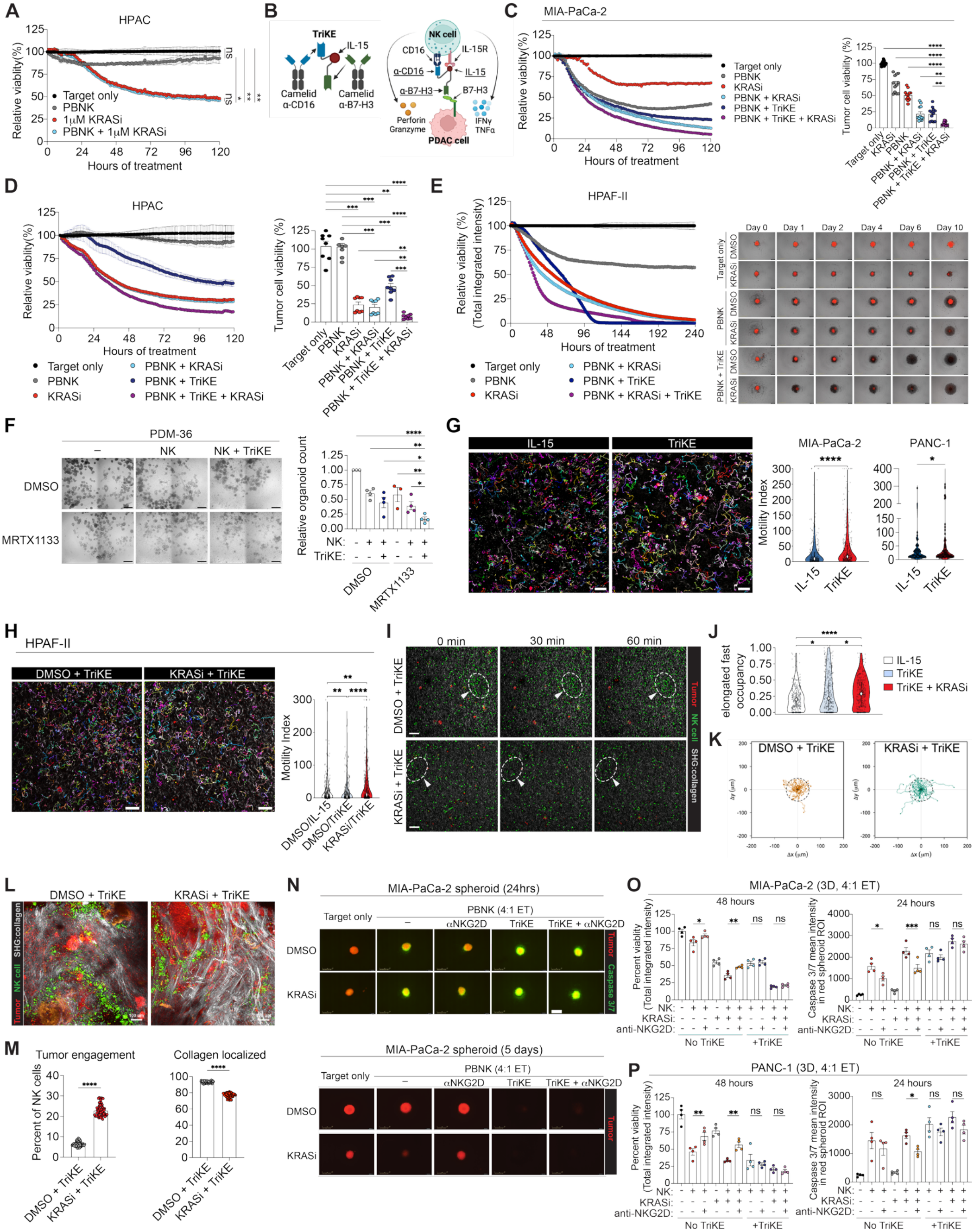
B7-H3 targeting TriKE maximizes NK cell motility and PDAC cell killing in combination with KRASi. (**A**) Relative viability curves from 2D Incucyte real-time killing assay on HPAC cells. One representative dataset shown for 3 NK donors (n=3). (**B**) Schematic of the B7-H3 TriKE structure and immune synapse formation (right) with anti-CD16, anti-B7-H3 and IL-15 moieties. (**C-D**) Relative viability curves from 2D Incucyte real-time killing assay on MIA-PaCa-2 (**C**) and HPAC (**D**) cells. Each data point represents one technical replicate from 2 representative NK donors (n=2). (**E**) Relative viability curves from 3D Incucyte real-time killing assay on HPAF-II spheroids. One representative dataset shown for 3 NK donors (n=3). (**F**) Images and quantification (right) for PDM-36 primary PDAC organoid co-cultured with PBNK cells (4:1 ET) with KRASi (MRTX1133, 1μM) for 72 hours. Each data point represents one biological replicate. n=3 (no NK conditions) and n=4 (NK donors). (**G**) Representative track overlay images from multiphoton imaging and quantification right of PBNK motility with MIA-PaCa-2 or PANC-1 tumor cells in 3D collagen matrices with indicated treatments. Data represents n=3 (MIA-PaCa-2) and n=1 (PANC-1) independent experiments and PBNK donors. Scale bar: 100μm. (**H**) Representative track overlay images as in (G) for HPAF-II cells. Data shown for n=3 independent experiments and PBNK donors. Scale bar: 100μm. (**I**) Representative 0, 30 and 60 minute frame images of NK cells and HPAF-II cells co-cultured in a 3D collagen matrix captured via multiphoton microscopy. Arrows: NK cells that have migrated compared to starting time point. Scale bar: 100μm. Representative images from one biological replicate from (H) is shown. (**J**) Fraction of NK cells with elongated-and-fast phenotype from analysis of (H-I). (**K**) Spider plots demonstrating NK trajectories for 1 hour time-lapse imaging with 1 minute intervals in 3D collagen matrices shown in (I). Each plot shows 50 randomly selected tracks continuously observed throughout the 1 hour interval. (**L**) Representative single frame images from time-lapse multiphoton imaging of ex vivo live PDAC tumor slices co-cultured with NK cells and treated with KRASi and B7-H3 TriKE. Scale bar: 100μm. n=2 tumor slices. (**M**) Quantification of tumor engagement and collagen localization of NK cells from (L). (**N**) Images of MIA-PaCa-2 spheroids in an Incucyte assay with NKG2D blocking (10μg/mL) at 24 hours (top) and 5 days (lower). Caspase 3/7 only shown and quantified for 24 hour time point. Scale bar: 800μm. (**O-P**) Quantification of spheroid viability and Caspase 3/7 intensity for MIA-PaCa-2 (O) and PANC-1 (P) spheroids in Incucyte killing assay represented in (K). Also see Supplemental Figure 6D and 6E. Data from one PBNK donor from n=2 per cell line shown. All data are presented as mean ± SEM. *P<0.05, **P<0.01, ***P<0.001 and ****P<0.0001

In vitro 2D assays demonstrated a significant increase in tumor cell killing by NK cells when combined with the B7-H3 TriKE (**Figure 4C** and **Supplemental Figure 5A**). HPAC cells, which are relatively resistant to natural cytotoxicity, were susceptible to B7-H3 TriKE-mediated ADCC (**Figure 4D** and **Supplemental Figure 5B**), and NK cell-mediated tumor cell killing with the B7-H3 TriKE was significantly enhanced by co-treatment with KRASi. Across all three cell lines tested, we determined that the combination of NK cells, B7-H3 TriKE and KRASi consistently resulted in superior tumor killing, mediating rapid and complete elimination of tumor cells in 2D and 3D spheroid assays (**Figure 4E** and **Supplemental Figure 5C**). To validate our findings from tumor cell lines, we performed a co-culture assay with NK cells and patient-derived *KRAS*^G12D^-mutant primary PDAC organoids, PDM-36 **(Figure 4F**). Consistent with our earlier findings, PBNK cells combined with KRASi partially suppressed organoid growth, while addition of the B7-H3 TriKE significantly enhanced organoid killing and resulted in near-complete elimination of organoids within 72 hours. In contrast, KRASi did not impact NK cell degranulation, IFN-γ or TNFα release against K562 targets, which do not harbor KRAS mutations. We conclude that KRASi has no direct impact on NK cell natural cytotoxicity or ADCC (**Supplemental Figure 5E**).

In addition to tumor cell killing, we assessed the impact of B7-H3 TriKE treatment on NK cell motility in 3D collagen matrices. The B7-H3 TriKE significantly increased the 3D motility of NK cells in MIA-PaCa-2, PANC-1 and HPAC tumor cell-containing collagen matrices compared to IL-15 stimulation alone, except for HPAF-II cells (**Figure 4G-4I**, and **Supplemental Figure 5F-5G**). This effect was further enhanced by the addition of KRASi. TriKE treatment alone resulted in a shift towards an elongated-and-fast phenotype, which was significantly enhanced when combined with KRASi (**Figure 4J**). Furthermore, origin-centered NK cell trajectories demonstrated increased spatial exploration by NK cells with KRASi and TriKE combination treatment compared to TriKE monotherapy (**Figure 4K** and **Supplemental Figure 5H**). In live primary tumor slices examined ex vivo, the combination of KRASi and B7-H3 TriKE significantly increased the fraction of tumor cell-engaged NK cells with a corresponding reduction in stromal or collagen localization compared to TriKE treatment alone (**Figure 4L** and **4M**). Together, these data suggest that KRASi in combination with TriKE treatment promotes NK cell positioning away from stromal regions and towards engagement with tumor cells. Additionally, B7-H3 TriKE therapy in combination with KRAS inhibition improves NK migration, tumor-cell engagement and tumor killing.

**FIGURE 5.**
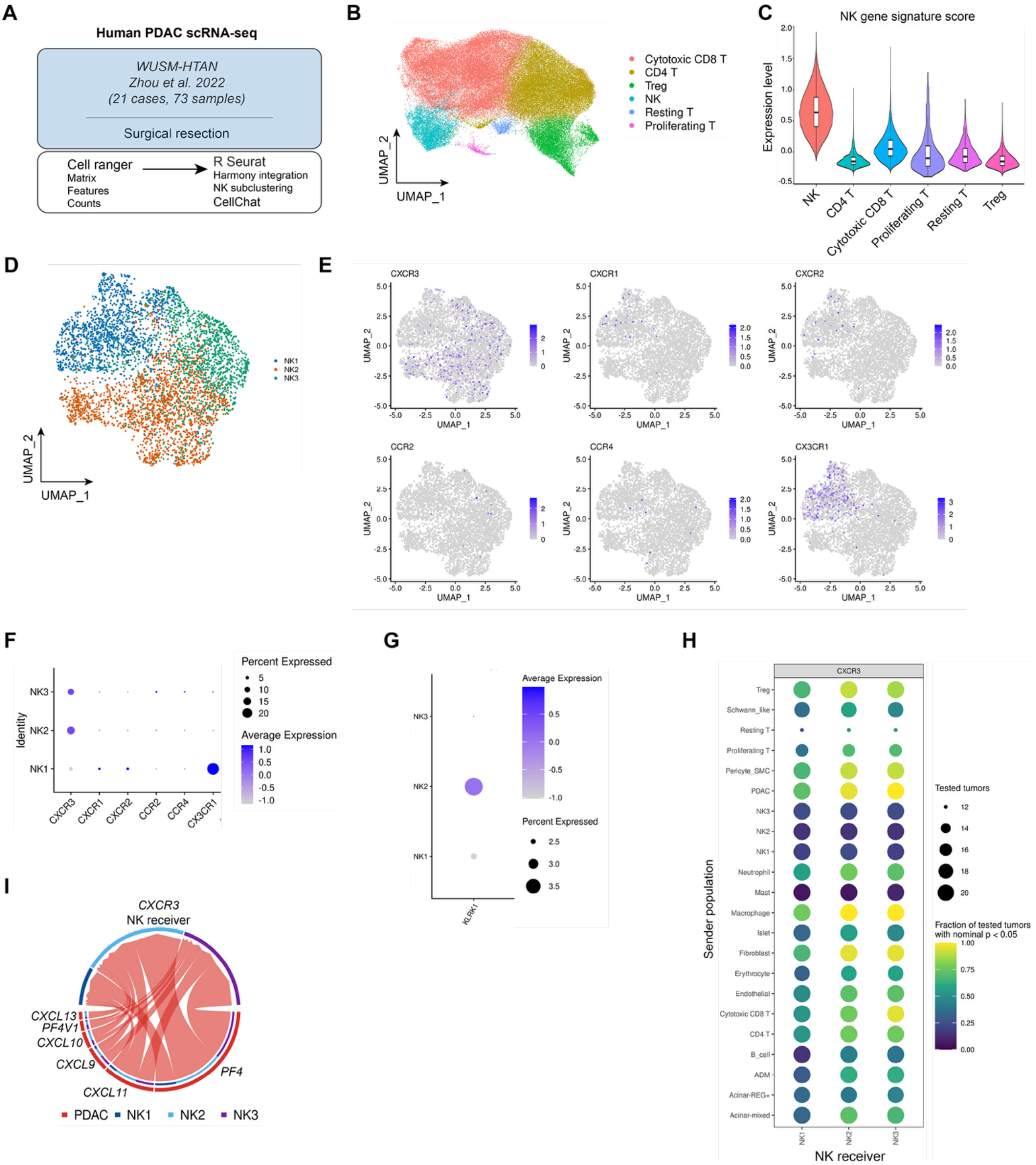
Tumor-infiltrating NK cell subsets express CXCR3 and interact with tumor cells via chemokine signaling in PDAC patients. (**A**) Schematic of single-cell RNA sequencing data set^32^ and analysis workflow. (**B**) UMAP plot showing clustering of NK and T cells in the PDAC patient tumor in the scRNA-seq analysis. (**C**) Violin plot showing expression of the 13 gene NK signature^55^ in the indicated T and NK clusters resolved in (B). (**D**-**E**) UMAP plots showing NK cell subtype clusters (D) and distribution of chemokine receptor expression in the NK cell population (E). (**F**-**G**) Dot plot of indicated chemokine receptor expression (F) and *KLRK1* (NKG2D) expression across the clusters representing NK1, NK2, and NK3 subtypes resolved in the UMAP plot in (D). (**H**) Dot plot from CellChat analysis depicting inferred interactions between CXCR3 on NK cells by subtype, and tumor, immune and stromal cell populations identified in the scRNA-seq analysis. (**I**) Chord diagram from CellChat analysis depicting ligand-receptor interactions between PDAC cells (sender) and CXCR3 on NK cell subtypes (receiver). Wider ribbons indicate a stronger interaction score. Data shown is the mean of the interaction strength across all tumors (n=20). One tumor was excluded due to undetected ligand and/or receptor expression. *P<0.05, **P<0.01, ***P<0.001 and ****P<0.0001

### Anti-tumor NK cell natural cytotoxicity but not ADCC is dependent on NKG2D signaling

The MHC class I chain-related protein A (MICA) and B (MICB), and the ULBP proteins are stress-induced ligands that bind to the NKG2D activating receptor on NK cells. Ligation of NKG2D is sufficient for immune synapse formation and NK degranulation^53,54^. Given that we observed a significant increase in MICA in HPAF-II cells and a consistent increase in ULBP4 and ULBP5 transcript levels in all four cell lines in our RNA-seq and qRT-PCR data (**Figure 2**), we sought to determine whether the enhanced NK cell cytotoxicity in the context of KRAS inhibition is due to NKG2D signaling. Upregulation of ULBP transcripts was validated in human primary organoids treated with MRTX1133 or daraxonrasib **(Supplemental Figure 6A** and **6B**). We hypothesized that blocking NKG2D on NK cells would reduce tumor cell killing. Indeed, blocking NKG2D in real-time killing assays diminished tumor cell killing by NK cells alone and in combination with KRASi in 2D (**Supplemental Figure 6C**) and 3D spheroid assays (**Figure 4N-4P**, and **Supplemental Figure 6D-E**). Furthermore, as we anticipated, NKG2D blocking did not significantly impede tumor cell killing induced by the B7-H3 TriKE, which occurs via ADCC. Overall, this data suggests that KRASi upregulates expression of NKG2D ligands on tumor cells, which in turn promote PDAC cell recognition and killing by NK cells.

**FIGURE 6.**
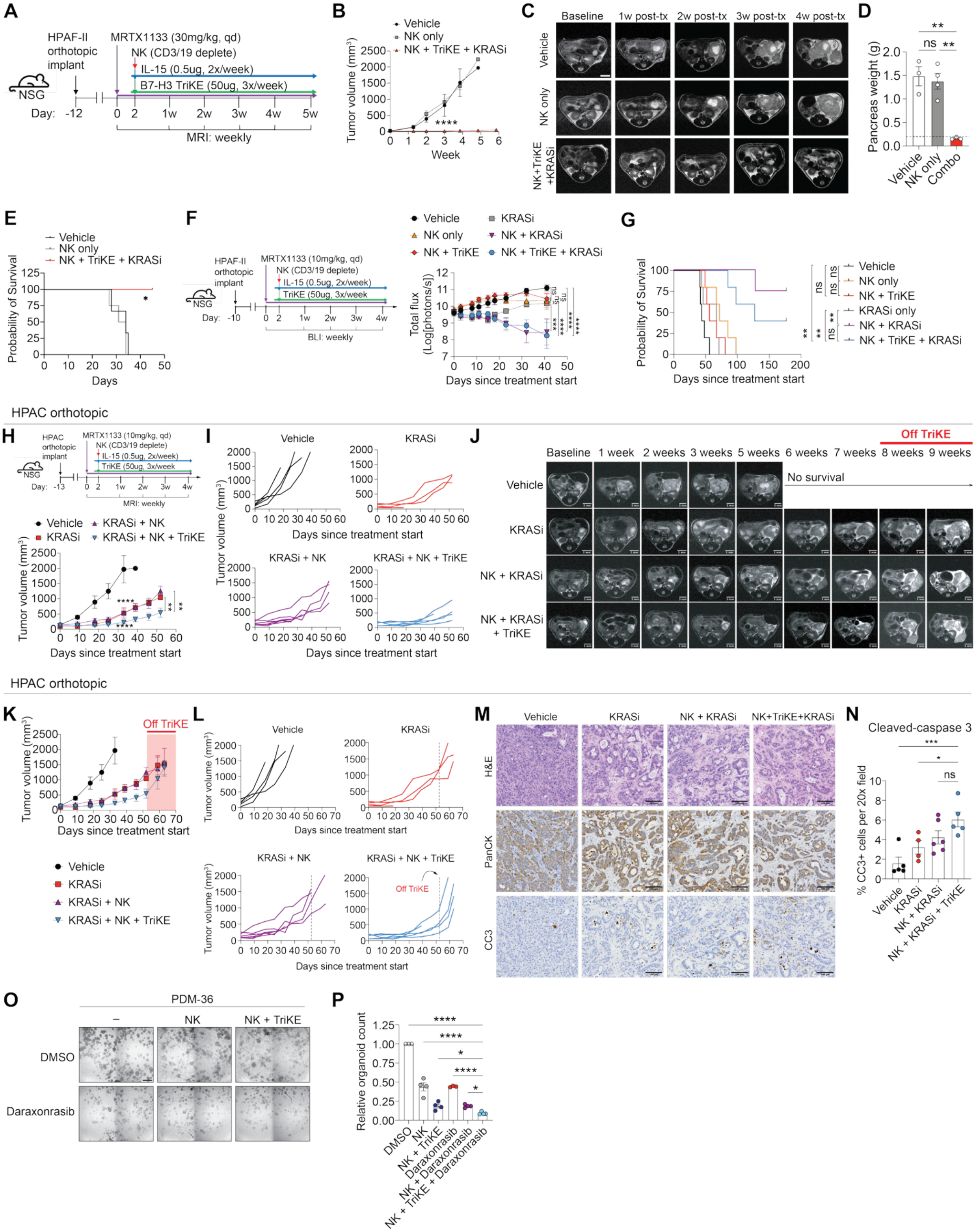
KRAS inhibition enhances tumor control in combination with NK cell engager therapy in PDAC. (**A**) Schematic of experiment and treatment regimen. (**B-D**) Tumor volume curves (B), representative MRI images (C), final pancreas/tumor weight (D), and survival of mice (E) with orthotopic HPAF-II tumors. n=3 (vehicle and combo) and n=4 (NK only). Scale bar = 5 mm. (**F**) Treatment schematic (left) and radiance from BLI of HPAF-II orthotopic tumors in NSG mice monitored over time with indicated treatments. n=5 per group, except n=4 for NK + KRASi. (**G**) Kaplan-Meier disease-specific survival of mice from (F). (**H**) Tumor volume for HPAC orthotopic tumors in NSG mice over time, measured by MRI. (**I**) Growth curves for individual mice presented in (H). (**J**) Representative MRI images for data presented in (H and I). (**K**) Mean tumor volume of HPAC orthotopic tumors presented in (H) after stopping TriKE treatment at indicated time point. (**L**) Tumor volumes for individual mice presented in (I) and (K) after stopping TriKE treatment. (**M**) Representative histological images from IHC staining of HPAC orthotopic tumors with indicated treatments from (K) at study endpoint. (**N**) Quantification of images in (M). Vehicle: n=5, KRASi: n=4, n=6 for rest. (**O**) Representative images of PDAC organoids at 72 hours after co-culture with PBNK cells along with indicated treatments. (**P**) Quantification of (O). Data represents 4 PBNK donors (n=4). For (B) and (F), P value by two-way ANOVA with post-hoc Tukey’s. For (D), one-way ANOVA with post hoc Tukey’s. For (E) and (G), Log-rank test. For (H), P value by two-way ANOVA with post hoc Dunnett’s multiple comparison to vehicle cohort. In contrast, P value at final time point by Welch’s one-way ANOVA with post hoc Dunnett’s T3 on area under the curve analysis comparing the remaining surviving groups. For (N) and (P), P value by one-way ANOVA with post hoc Dunnett’s multiple comparison. All data are presented as mean ± SEM. *P<0.05, **P<0.01, ***P<0.001 and ****P<0.0001

### Single-cell RNA sequencing of human PDAC tumors supports the presence of CXCR3+ tumor-infiltrating NK cells

Next, we investigated the characteristics of tumor-infiltrating NK cells in human PDAC by performing secondary analysis of human PDAC patient single-cell RNA sequencing data from the WUSM-HTAN study^32^ (**Figure 5A**). A total of 73 samples representing 21 patients (i.e. tumors) were analyzed. Supervised clustering by uniform manifold approximation and projection (UMAP) resolved major cell populations (**Supplemental Figure 7A-C)** including T lymphocyte and NK cell populations (**Figure 5B**, and **Supplemental Figure 7D-7E)**, in line with the original study. The resulting NK cell cluster displayed high expression of a 13-gene NK cell signature^55^, validating the population further (**Figure 5C**). Sub-clustering separated the NK cells into three transcriptional states, which aligned with the previously described NK1, NK2 and NK3 subsets^33^ (**Figure 5D**, and **Supplemental Figure 7F-J**). Of the chemokine receptors that we had screened in our prior in vitro studies, *CXCR3* transcripts were detected in the overall NK cell population, and in the cytotoxic and proliferating T cell compartments, reinforcing its association with an activated lymphocyte phenotype (**Supplemental Figure 7K**). *CX3CR1*, which has a well-known role in NK recruitment, was also detected at above average expression levels in NK cells compared to the T cell populations. In comparison, expression of the other chemokine receptors (*CXCR1*, *CXCR2*, *CCR2* and *CCR4*) was low in NK cells. A similar trend was observed when comparing CXCR3 expression in NK cells across individual patient tumors, noting that some tumors had higher *CXCR3* expression on their NK cells in contrast to others (**Supplemental Figure 7L**). When comparing the expression of the chemokine receptors between the NK1/2/3 subtypes, *CXCR3* expression was highest in the NK2 population, followed by the NK3 cells (**Figure 5E** and **5F**). In contrast, *CXCR3* expression was minimal in the NK1 subtype. Instead, the NK1 subtype displayed high expression of *CX3CR1,* consistent with prior characterization^33^. Expression of *KLRK1* (encodes NKG2D) was also co-expressed in the NK2 population (**Figure 5G**).

**FIGURE 7.**
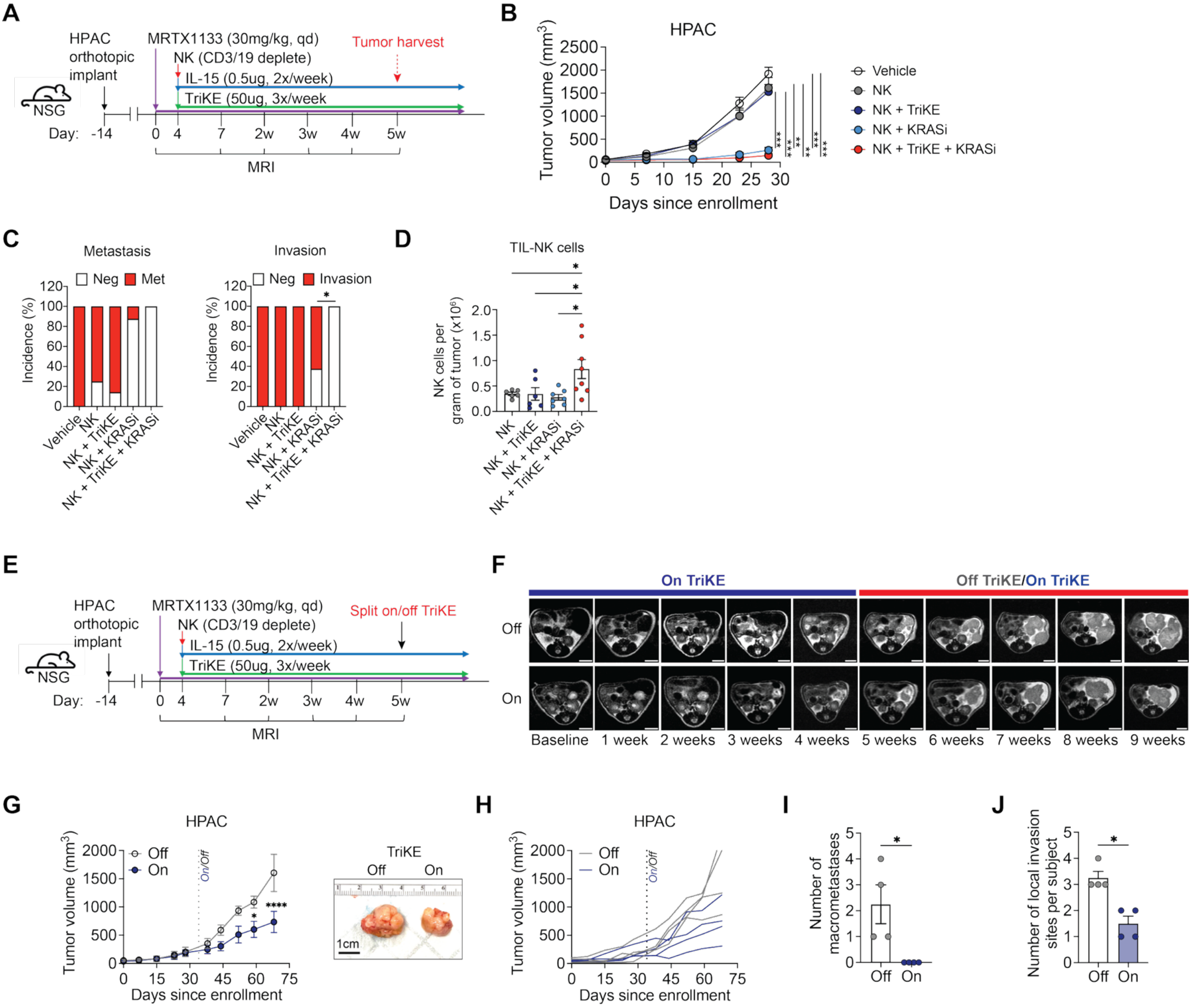
KRASi and NK cell engager therapy promote NK cell infiltration into tumors and provide superior disease control. (**A**) Schematic of in vivo experiment in NSG mice with orthotopic HPAC tumor engraftment and indicated treatments. (**B**) Tumor volume assessed by MRI for HPAC orthotopic tumors in NSG mice. N=8 mice per group. (**C**) Incidence of metastasis and local invasion in HPAC orthotopic tumor bearing mice treated for 4 weeks in (B). (**D**) NK cell infiltration per gram of tumor in HPAC orthotopic tumors at 4 week post-NK cell infusion with indicated treatments. Each data point represents a biological replicate/mouse. N=6-8 per group. (**E**) Schematic of in vivo experiment in NSG mice with orthotopic HPAC cell engraftment and the treatments administered. Red arrow is when half of the animals enrolled were taken off of B7-H3 TriKE treatment. n=4 mice per group. (**F**) Representative MRI images of mice treated as per (E). (**G**) Mean tumor volume measured by MRI with representative gross image of tumor at study endpoint. (**H**) Tumor volumes for individual mice in (G). (**I-J**) Number of macro-metastases (I) and local invasion sites (J) at experimental endpoint (9 weeks) for mice in (H). For (B), P value by two-way ANOVA with post hoc Tukey’s multiple comparison testing. In (C), Fisher’s exact test. For (D), P value by one-way ANOVA with post hoc Dunnett’s. In (G), two-way ANOVA with post hoc Šídák’s multiple comparison test was performed. For (I) and (J), P-value by Welch’s t-test. All data are presented as mean ± SEM. *P<0.05, **P<0.01, ***P<0.001 and ****P<0.0001

We performed CellChat^56^ analysis to infer chemokine interactions with intratumoral NK cells. While several potential interactions were indicated between NK cells and other cell types in the tumor as expected (**Supplemental Figure 7M**), focused interrogation of CXCR3 signaling strongly supported an interaction between PDAC cells and *CXCR3* in NK cells (**Figure 5H**). This inferred interaction was mediated in part by *CXCL9/10/11* from PDAC cells, with the strongest correlation between PDAC cells and the *CXCR3*-expressing NK2 and NK3 subtypes in our dataset (**Figure 5I**). Overall, these findings provide additional evidence supporting the CXCR3 signaling interaction between PDAC cells and intratumoral NK cells, which can be augmented upon KRAS inhibition to enhance anti-tumor immunity.

### KRASi potentiates NK cell anti-tumor immunity in vivo

Next, we evaluated the in vivo efficacy of KRAS inhibition and NK cell therapy. Given that the B7-H3 TriKE triggers ADCC by binding to CD16, which is poorly expressed on murine NK cells, we utilized the NSG strain, which provides the ability to engraft human tumor cells and permits treatment with adoptively transferred human NK cells from healthy donors that can respond to B7-H3 TriKE treatment. We conducted a pilot study where HPAF-II cells were implanted orthotopically in NSG mice to validate our treatment regimen (**Figure 6A**). Mice were treated with KRASi (MRTX1133, 30 mg/kg, qd) once tumors exceeded 5 mm in the longest axis as measured by MRI. Two days later, mice received one infusion of 2x10^6^ PBNK cells that had been primed with IL-15. B7-H3 TriKE treatment was dosed at 50 ug per mouse, three times per week. Throughout the study, all mice also received a basal-dose of IL-15 (0.5 ug, twice per week) to control for the IL-15 signal provided by the B7-H3 TriKE. Tumor growth was monitored by MRI. In our pilot cohort, mice treated with the combination of NK cells, TriKE, and KRAS inhibitor exhibited complete suppression of tumor growth compared to mice treated with vehicle or NK cells alone (**Figure 6B** and **6C**). This was accompanied by significantly lower pancreas weights at study endpoint (**Figure 6D**) and a clear survival benefit, with no mortality events in the combination-treated mice (**Figure 6E**). No adverse changes in body weight due to potential treatment toxicities were observed (**Supplemental Figure 8A**).

Based on these promising results, we expanded our pilot study and evaluated the efficacy of individual treatment arms using the HPAF-II orthotopic model in a new cohort of NSG mice (**Figure 6F**). To expand our therapeutic window, we reduced the dose of KRASi (MRTX1133) to 10 mg/kg, determined based on single-agent MRTX1133 treatment of orthotopic tumor bearing mice (**Supplemental Figure 8B)**. Serial bioluminescence imaging demonstrated that vehicle, NK cells alone, or NK cells plus TriKE were insufficient in controlling tumor progression, whereas KRASi-containing NK cell regimens led to sustained tumor regression (**Figure 6F** and **Supplemental Figure 8C**) and lower final tumor weight (**Supplemental Figure 8D**). Analysis of disease-specific survival mirrored these findings, with the longest benefit observed in the NK cell therapy and KRASi combination arms and limited benefit from NK cells alone or in combination with TriKE treatment in the absence of KRAS inhibition (**Figure 6G**). Interestingly, no significant differences in tumor growth or disease-specific survival of mice in the NK cells plus KRASi (with IL-15 supplementation) versus NK cells combined with TriKE and KRASi treatment were observed. This prompted us to further examine the functionality of the TriKE in vivo and delineate the relative contribution of natural cytotoxicity versus ADCC in tumor control.

### B7-H3 NK engager therapy is necessary for anti-tumor NK cell response in a model resistant to natural cytotoxicity

In the HPAF-II orthotopic model described above, KRAS inhibition significantly enhanced NK cell function to drive tumor control. However, we did not observe an additional benefit of B7-H3 TriKE therapy in the context of KRAS inhibition. We hypothesized that this could be due to induction of a strong NK cell-mediated natural cytotoxicity response supported by exogenous IL-15 in combination with KRAS inhibition, which could mask the therapeutic effects of B7-H3 TriKE-driven ADCC. To better evaluate the therapeutic efficacy of the B7-H3 TriKE, we utilized a xenogeneic model in which we orthotopically implanted HPAC cells into NSG mice. We chose HPAC cells because in our in vitro experiments, they exhibited resistance to NK cell-mediated natural cytotoxicity compared to the other PDAC cell lines (**Figure 4A, 4D** and **Supplemental Figure 6C**). Furthermore, KRASi treatment of HPAC cells did not cause an increase in tumor killing by NK cells without the addition of the TriKE. Therefore, we hypothesized that activating ADCC via TriKE treatment may be necessary for anti-tumor NK cell function against tumors resistant to natural cytotoxicity. Indeed, in the HPAC orthotopic model, adoptively transferred NK cells in combination with KRASi failed to improve disease control compared to KRASi monotherapy (**Figure 6H-6J** and **Supplemental Figure 8E**). Yet, in line with our hypothesis, the addition of B7-H3 TriKE to NK cell and KRASi treatment significantly enhanced tumor control, providing the greatest overall reduction in tumor burden. Notably, discontinuation of TriKE administration at approximately 8 weeks post-treatment initiation resulted in a rapid acceleration of tumor regrowth, confirming that sustained ADCC activation via B7-H3 TriKE binding is important for maintaining anti-tumor NK cell immunity against tumors that respond poorly to natural cytotoxicity (**Figure 6J**-**6L**). Additionally, mice that had received TriKE treatment had similar incidence of local invasion at the endpoint but demonstrated a lower incidence of metastasis and modestly prolonged survival, even after discontinuation of TriKE treatment (**Supplemental Figure 8H** and **8I**). Histological analysis of tumors from TriKE-treated mice demonstrated increased apoptosis, measured by cleaved-caspase 3 (**Figure 6M** and **6N**). To reinforce our in vivo data with MRTX1133, we treated primary PDAC organoids with daraxonrasib in combination with PBNK cells and B7-H3 TriKE. Indeed, organoid killing was significantly enhanced with the combination of PBNK cells, B7-H3 TriKE and daraxonrasib compared to control arms (**Figure 6O** and **6P**). Taken together, these data suggest that while KRAS inhibition primes natural cytotoxicity in permissive models, targeted ADCC engagement via B7-H3 TriKE co-treatment is important for achieving maximal and durable anti-tumor NK cell function in PDAC tumors.

### B7-H3 TriKE and KRAS inhibition promote NK cell infiltration in PDAC tumors

To directly assess NK cell infiltration in PDAC tumors in response to KRASi and B7-H3 TriKE treatment we again orthotopically implanted HPAC cells into a separate cohort of NSG mice. Four weeks after NK cell adoptive transfer, tumors were harvested for analysis of tumor burden, tumor spread, and tumor-infiltrating NK cells (TI-NKs) by flow cytometry (**Figure 7A** and **7B**, and **Supplemental Figure 9A**). Mice that received NK cells and KRASi co-treatment, with and without B7-H3 TriKE had significantly better tumor control (**Figure 7B**) and lower final tumor weights (**Supplemental Figure 9B**). In line with the tumor growth kinetics in our survival study (**Figure 6H**) at 4-weeks post-treatment initiation, there was no difference in tumor volume or tumor weight of mice treated with the B7-H3 TriKE versus mice that did not receive TriKE treatment along with NK cells and KRASi. Yet notably, mice treated with the combination of NK cells, TriKE and KRASi had no incidence of metastasis and a significantly lower incidence of local invasion (**Figure 7C** and **Supplemental Figure 9C**). Mesenteric lymph node enlargement was also lowest in animals treated with the combination of NK cells, TriKE and KRASi (**Supplemental Figure 9D**). Similarly, mice treated with NK cells and KRASi, with or without TriKE treatment, had lower spleen weights at endpoint (**Supplemental Figure 9E**). When assessing accumulation of NK cells in tumors, only the mice treated with NK cells, KRASi and B7-H3 TriKE combination therapy demonstrated a higher number of intratumoral NK cells (**Figure 7D**).

To further validate the therapeutic role of the B7-H3 TriKE, we treated a separate cohort of orthotopic HPAC tumor-bearing NSG mice with adoptively transferred NK cells, KRASi and B7-H3 TriKE (**Figure 7E**). Four weeks after adoptive transfer, we split the cohort and stopped TriKE treatment in half of the animals, while continuing TriKE treatment in the other half. Stopping TriKE treatment accelerated tumor growth, as assessed by MRI, resulting in significantly higher tumor burden at endpoint (**Figure 7F-7H**, and **Supplemental Figure 9G**). Interestingly, despite growth in the primary tumors, mice that remained on TriKE had no metastasis (**Figure 7I**) and reduction in local invasion (**Figure 7J** and **Supplemental Figure 9H**), indicative of better overall disease control. While intratumoral NK infiltration was not assessed, the mice that remained on TriKE demonstrated a trend towards a higher number of circulating NK cells, though this difference was not statistically significant (**Supplemental Figure 9I**). No toxicity of continuous TriKE treatment was observed based on regular body weight measurements (**Supplemental Figure 9J**). Overall, these data suggest that KRASi and B7-H3 TriKE combination treatment enhances NK cell infiltration into PDAC tumors and promotes durable tumor control.

## DISCUSSION

The efficacy of immune checkpoint blockade in PDAC remains limited due to a highly desmoplastic TME that spatially excludes cytotoxic cells and causes localized immune dysfunction. Furthermore, PDAC cells evade adaptive immunity through intrinsic mechanisms, including the downregulation of MHC class I and the upregulation of inhibitory checkpoints such as PD-L1^23^. Unlike conventional T cells which require MHC-presented peptide antigen, NK cells are not MHC-restricted and thus provide an alternative immunotherapeutic avenue in PDAC. Here, we demonstrate that oncogenic KRAS signaling contributes to NK cell immune evasion by regulating tumor cell recognition and chemokine-mediated NK cell trafficking. Pharmacologic KRAS inhibition increased the expression of NKG2D stress ligands and secretion of CXCR3-binding chemokines from tumor cells, which enhanced NK cell cytotoxicity and migration, respectively. Functional blockade of NKG2D and CXCR3 on NK cells attenuated these responses, supporting their roles in NK cell antitumor activity. We further identify B7-H3 as an actionable tumor antigen in PDAC, which we can target using an anti-B7-H3 TriKE developed by our group. We demonstrate that combining KRAS inhibition with the B7-H3 TriKE enhances NK cell-mediated tumor cell killing *in vitro* and *in vivo.* Importantly, the combination treatment not only suppressed the growth of the primary tumor mass but also reduced metastasis. Given that metastatic disease generally precludes curative surgical resection in PDAC, the reduction in metastatic burden strengthens the potential clinical significance of our combination therapy. Overall, our findings establish pre-clinical rationale for combining KRAS inhibition therapy with NK cell engager immunotherapy in PDAC.

The development of KRAS inhibitors is actively redefining the treatment of pancreatic cancer. In a recently completed phase 3 trial, the RAS(ON) inhibitor daraxonrasib demonstrated significant improvements in overall survival (13.2 versus 6.7 months; HR = 0.40) and progression-free survival (7.2 versus 3.6 months; HR = 0.49) compared with standard chemotherapy, leading to its FDA approval for previously treated metastatic PDAC^3^. However, no complete responses were reported, and several pre-clinical studies have identified resistance mechanisms via compensatory EGFR-PI3K signaling^6,41^ and a classical-subtype cellular program^4^. Accordingly, groups have explored combination approaches of chemotherapy or immunotherapy with KRAS inhibition to improve tumor control^6,13^. KRAS inhibition has been shown to promote CD8 T cell anti-tumor responses in combination with anti-PD1 therapy. Furthermore, KRAS^G12D^ inhibition has also been shown to remodel the immune landscape by reducing myeloid-derived suppressor cell accumulation to facilitate cytotoxic lymphocyte infiltration^57^. Our findings strengthen the emerging concept that KRAS inhibition enhances cytotoxic immune responses to PDAC and establishes a strong rationale for combining KRAS inhibition with antigen-directed NK cell engager therapy. Indeed, a principal finding of our study is that KRAS inhibition increases the susceptibility of PDAC cells to NK cell-mediated natural cytotoxicity. NK cell recognition of malignant cells is determined by the integration of signals from activating and inhibitory receptors, including NKG2D, which recognizes stress-inducible ligands such as MICA/B and members of the ULBP family. Although oncogenic transformation can induce cellular stress responses that promote the expression of NKG2D ligands, malignant cells frequently acquire mechanisms to evade recognition through altered ligand expression or shedding. Here, we demonstrate that KRAS inhibition increases the expression of NKG2D ligands, particularly ULBP proteins, and enhances NK cell-mediated cytotoxicity in a NKG2D-dependent manner. This suggests that further characterization of the molecular mechanisms governing NKG2D ligand expression and the relative contributions of individual ligands will be important for understanding how oncogenic KRAS regulates tumor cell immunogenicity.

In addition to tumor cell recognition, effective NK cell-mediated antitumor immunity requires efficient trafficking and spatial engagement with malignant cells. Although NK cell infiltration in PDAC has generally been considered limited, our spatial proteomics analysis of human PDAC specimens revealed that NK cells were present within the tumor microenvironment and were more abundant than CD8⁺ T cells in some tumors. However, these tumor-infiltrated NK cells were predominantly localized within stromal regions and spatially separated from malignant epithelial cells. This is in line with a recent study demonstrating that the dense collagen architecture of PDAC restricts the migration and antitumor activity of endogenous and engineered lymphocytes^58^. These findings underscore the importance of considering the spatial organization of immune cells within tumors, since the mere presence of cytotoxic lymphocytes within the tumor microenvironment does not necessarily translate into physical tumor cell engagement that is essential for tumor killing. Furthermore, we characterized the spatiotemporal behavior of NK cells and determined how these characteristics are influenced by KRAS. Notably, the observed shifts in the CXCL9/10/11 – CXCR3 axis in the context of literature highlight how distinct chemokine signaling networks can differentially drive recruitment of distinct NK cell subtypes that can have varying effector functions. Previous work has shown that the chemokine receptor CXCR3 promotes the infiltration of T cells and NK cells into tumors^50^. In murine models of lymphoma, NK cell accumulation in tumors was found to be dependent on CXCR3 expression^51^. Similarly, in a murine model of colorectal cancer liver metastases, Cxcr3-dependent recruitment of CD49a+ ILC1-like NK cells in response to macrophage-derived Cxcl9 and Cxcl10 contributed to metastatic tumor control^59^. Here, we demonstrate that pharmacologic KRAS inhibition increases PDAC cell secretion of the IFN-γ-responsive chemokines CXCL10 and CXCL11, resulting in recruitment of CXCR3^+^ NK cells. In the context of the desmoplastic PDAC TME, increased CXCR3-dependent migration through collagen rich regions may be particularly important for improving NK cell access to carcinoma cells. Furthermore, these findings have implications for engineered CAR-NK cell therapies, where inadequate tumor trafficking remains a major limitation in solid malignancies. Prior studies have demonstrated that engineering CAR-NK cells to express chemokine receptors, including CXCR1 and CXCR2, can enhance their recruitment toward tumors expressing cognate chemokines^60^. Our findings suggest that CXCR3 expression, particularly in the context of KRASi, could similarly be exploited to improve the trafficking of engineered NK cells toward KRAS inhibitor-treated PDAC tumors.

Despite the enhanced tumor cell immunogenicity and NK cell trafficking upon KRAS inhibition, our data suggests that additional therapeutic strategies, such as NK cell engagers, are likely necessary to overcome the heterogeneous susceptibility of PDAC tumors to natural cytotoxicity. Our B7-H3 TriKE^52^, which consists of anti-CD16 and anti-B7-H3 moieties, anchors NK cells directly to carcinoma targets to induce immunological synapse formation and activate ADCC, effectively bypassing reliance on natural cytotoxicity ligands. This is supported by our data showing that NKG2D-blocking in the presence of B7-H3 TriKE treatment did not significantly reduce tumor cell killing. To our knowledge, this study provides the first demonstration that rationally combining an antigen-targeted NK cell engager with targeted oncogene inhibition can enhance NK cell anti-tumor immunity.

Several considerations are important for translating these findings into an effective therapy. Although our 3D collagen matrix model provides a powerful platform for investigating NK cell motility within fibrous ECM environments, it does not fully recapitulate the complexity of human PDAC, including the contributions of cancer-associated fibroblasts, suppressive myeloid populations, vascular architecture, and heterogeneous extracellular matrix organization. Studies that incorporate additional cell types in 3D matrices and vascularized microfluidic systems will therefore likely be necessary to further characterize CXCR3-dependent migration of NK cells and tumor cell engagement in the context of KRASi. Likewise, in order to evaluate the B7-H3 TriKE in vivo, which only functions with human NK cells, we were limited to using the NSG strain, which lacks a fully intact immune system. Further studies in humanized NSG mice may reveal additional mechanisms through which KRASi and B7-H3 TriKE combination therapy regulates the crosstalk between NK cells and other immune populations. Lastly, the extent to which the combined effects of KRAS inhibition and B7-H3 TriKE treatment are influenced by tumor heterogeneity, the expression of activating and inhibitory NK cell ligands, and adaptive resistance mechanisms remains to be determined.

In summary, our findings reveal that oncogenic KRAS signaling contributes to NK cell immune evasion in PDAC by modulating tumor cell recognition and chemokine-associated immune cell trafficking. Pharmacologic KRAS inhibition increases the expression of NK cell-activating stress ligands and promotes CXCR3-dependent migration, addressing two parallel barriers to effective innate immune surveillance. Furthermore, combining KRAS inhibition with B7-H3-targeted TriKE therapy enhances NK cell-mediated cytotoxicity, supporting a therapeutic strategy that integrates tumor-intrinsic reprogramming with antigen-directed immune cell activation that successfully overcomes spatial exclusion and resistance to natural cytotoxicity. Our group has initiated a first-in-human phase Ia/Ib clinical trial (NCT07541573) to evaluate the safety of monotherapy B7-H3-targeted TriKE (GTB-5550) in patients with PDAC, along with other advanced solid tumors. Our preclinical findings provide a rationale to evaluate B7-H3 TriKE and daraxonrasib combination therapy for patients with PDAC in subsequent phase 1 trial, which we are actively planning.

## ACKNOWLEDGEMENTS

We thank members of the Miller, Cichocki, and Provenzano labs for helpful discussion regarding this work. We thank Hongrong Zhang and Priyanila Magesh for assistance with mouse surgeries and experiments. This work was supported in part by the resources and staff at the University of Minnesota University Imaging Centers (SCR_020997), University of Minnesota Genomics Core, Masonic Cancer Center, the Masonic Cancer Center Pathology Core (NIH P30 CA77598) and the Minnesota Supercomputing Institute (MSI) at the University of Minnesota. This work was supported by the NIH F30CA301797 (P.B.D), NIH MSTP grant T32 GM156735 (P.B.D), NIH U54CA268069 CCBIR Center for Multiparametric Imaging of Tumor Immune Microenvironments (C-MITIE) (P.P.P), NIH R01CA286615 (P.P.P), NIH P01CA254849 Project 2 (P.P.P), NIH R35CA283892 (J.S.M), and American Cancer Society Discovery Boost DBG-24-1322329-01-IBCD (P.P.P). The content is solely the responsibility of the authors and does not necessarily represent the official views of the National Institutes of Health.

## AUTHOR CONTRIBUTIONS

P.B.D, J.S.M, F.C, and P.P.P conceived and designed the project. P.B.D formed the methodology and performed experiments including killing assays, functional assays, migration studies, MPLSM imaging, qRT-PCR, computational analyses and in vivo mouse studies. C.D.Z assisted in 3D migration studies, developed methodology for and performed 3D single-cell motility and morphological analyses, and assisted with in vivo mouse experiments. B.Z assisted with performing in vitro experiments and data analysis. Y.S. led and managed B7-H3 TriKE production and validation. C.M and S.F handled the mouse colony, and with B.t.D and L.B assisted with in vivo mouse experiments. M.F provided scientific guidance and directed TriKE resources. P.P.P performed spatial proteomics data analysis, contributed to 3D migration assay methodology and assisted with data analysis. J.S.M and P.P.P provided funding for the study. F.C provided scientific guidance, contributed to experimental planning and assisted with data analysis. P.B.D interpreted the data with assistance from J.S.M, F.C and P.P.P. P.B.D wrote and revised the manuscript with editing assistance from J.S.M, F.C, and P.P.P.

## SUPPLEMENTAL INFORMATION

### SUPPLEMENTAL METHODS

#### Cell-cell communication analysis

Cell–cell communication was inferred independently within each of 21 PDAC tumors using CellChat (v2.1.2) and the human CellChatDB protein-signaling database^1^. RNA counts were library-size normalized (scale factor, 10,000) and log1p-transformed. Candidate ligand–receptor pairs were selected with variable.both=FALSE. Communication probabilities were estimated using arithmetic mean expression (type=“truncatedMean”, trim=0), without population-size weighting or PPI projection. Interactions involving populations with ≤10 cells per tumor were excluded. Positive communication scores with nominal permutation *P*<0.05 were considered significant (100 permutations; seed=42). CXCR3 bubble plots summarized the fraction of tested tumors exhibiting at least one significant CXCR3-associated interaction for each sender–NK receiver combination. Tumor-specific objects were aligned and combined using mergeCellChat; cohort chord weights were calculated separately as mean per-tumor inferred communication strengths. Eligible non-significant or unselected interactions contributed zero, whereas unavailable populations were excluded from averaging. For aggregate-NK displays, eligible subtype edges were summed within each tumor before averaging.

#### NK cell migration and morphology analysis

##### Image processing and cell tracking

Bruker multiphoton time series were split into calibrated single-channel stacks (NK cells, tumor cells, and collagen SHG) with a custom Fiji (1) plugin, PPP Stack Organizer (https://github.com/cdzahm/PPP_Stack_Organizer). Stacks had 60s frame intervals, 5µm Z steps and XY pixel sizes of 1.10 to 1.83 µm. All later steps were run in Python 3.11, with voxel size and frame interval read from each file’s embedded metadata.

##### Drift correction

Stage drift was estimated as a rigid 3D translation on isotropically resampled volumes of the collagen channel. Each frame was registered to its neighbors within a sliding temporal window by phase cross-correlation with 10× subpixel upsampling (scikit-image (2, 3)). Shifts were applied to the NK and tumor channels by linear interpolation (SciPy (4)). Where registration was unreliable, the recording was inspected visually and left uncorrected if drift was negligible.

##### Segmentation

NK cells were segmented with Cellpose-SAM (5, 6) (Cellpose 4.2.1, built-in cpsam_v2 weights, no retraining; flow threshold 0.4, minimum object size 5 px). Z sampling is coarse relative to NK cell size, so each time point was divided into overlapping 7-plane (4-plane stride), and the maximum-intensity z-projection of each slab was segmented in 2D. A cell seen in adjacent slabs was merged into one detection by chaining masks with intersection-over-union ≥ 0.3 (one-to-one greedy matching). The instance with the largest area × mean intensity was kept. Each cell’s Z position was the intensity-weighted centroid of the NK signal over its 2D mask, taken through the full stack depth. Cells touching the XY image border were kept for tracking but excluded from shape measurements.

##### Tracking

Detections were linked frame to frame by linear assignment (7) in LapTrack (8) on (x, y, z) coordinates. The maximum displacement was 15 µm per frame, with no gap closing, splitting or merging.

##### Per-cell measures

Each track was summarized as one value per cell. A measure was computed only for tracks with at least 3 frames; for shape measures, those frames had to pass the border check. Motion measures used XY displacements between consecutive frames, except where stated. We computed 41 candidate per-cell measures of NK cell shape and motion. Measures whose treatment effects were highly correlated across donors and conditions (|Spearman ρ| ≥ 0.8) were grouped, and one representative was kept per group. From these, we report the measures that were interpretable and changed in the same direction across donors:

- *Cell area*: median 2D mask area across frames.
- *Speed:* median XY displacement between consecutive frames (µm/min).
- *Arrest coefficient*: fraction of frame-to-frame steps shorter than one pixel.
- *Motility coefficient:* each track was fitted to a persistent random walk model (PRWM) (9) as previously described (10, 11). The model was fitted separately along x, y and z (11). For each axis, mean squared displacement (MSD) was computed by the method of overlapping intervals (12) and fitted to MSD(τ) = 2S^2^P[τ − P(1 − e^−τ/P^)] + 2σ^2^, where S is migration speed, P is persistence time and σ is positional noise. Each axis’s motility coefficient is μ = S^2^P, and a cell’s motility coefficient is μ_x_ + μ_y_ + μ_z_ (µm^2^/min) (11). Fits were bounded at S ≤ 20 µm/min and σ ≤ 100 µm (10, 11). On tracks where the cell moved persistently for the whole track, P could not be determined, so P was set to the track duration, (n − 1)Δt for a track of n frames. Only lags supported by at least 4 displacement pairs were used, and at least 4 lags including τ = 0 were required, so included tracks are ≥ 7 frames. Cells were included if the fit succeeded on all three axes.
- *Morphodynamic states*: each cell-timepoint was assigned to one of four states (round/elongated × slow/fast). Aspect ratio (major/minor axis of the fitted ellipse) and instantaneous XY speed were each split at their median. **State occupancy** is the fraction of a cell’s classified frames spent in each state, for cells with at least 10 classified frames.

##### Statistics and display

Cells were pooled by cell line across the donors that had every arm in a comparison, and tests were run on the pooled cells. Two groups were compared with a two-sided Mann–Whitney U test. Three groups were compared with a Kruskal–Wallis test, followed by Dunn’s test with Holm correction. Pairwise results were reported only when the Kruskal–Wallis p < 0.05 and were otherwise marked not significant. Significance thresholds were * p < 0.05, ** p < 0.01, *** p < 0.001 and **** p < 0.0001. Plots show a violin of the full distribution, up to 300 randomly sampled cells as points, and the median with interquartile range.

##### Software and code availability

Python 3.11.15 with NumPy 2.4.6 (13), SciPy 1.17.1 (4), pandas 3.0.5 (14), scikit-image 0.26.0 (2), tifffile 2026.3.3 (15), Cellpose 4.2.1 (5, 6) on PyTorch 2.5.1 (16), LapTrack 0.17.1 (8) and Matplotlib 3.11.1 (17). Image pre-processing used Fiji (1). Segmentation, tracking and model fitting were run on the Minnesota Supercomputing Institute (MSI) at the University of Minnesota. Analysis code is archived at https://github.com/cdzahm/krasi-nk-pdac-migration. Analysis code was developed with the assistance of Claude Chat and Claude Code (Anthropic; Claude Sonnet 5, Opus 5 and Opus 5.5). The authors supervised the analysis, reviewed the code and verified intermediate results before use and take full responsibility for the analysis.

## SUPPLEMENTAL FIGURES AND FIGURE LEGENDS

**Supplemental Figure 1.**
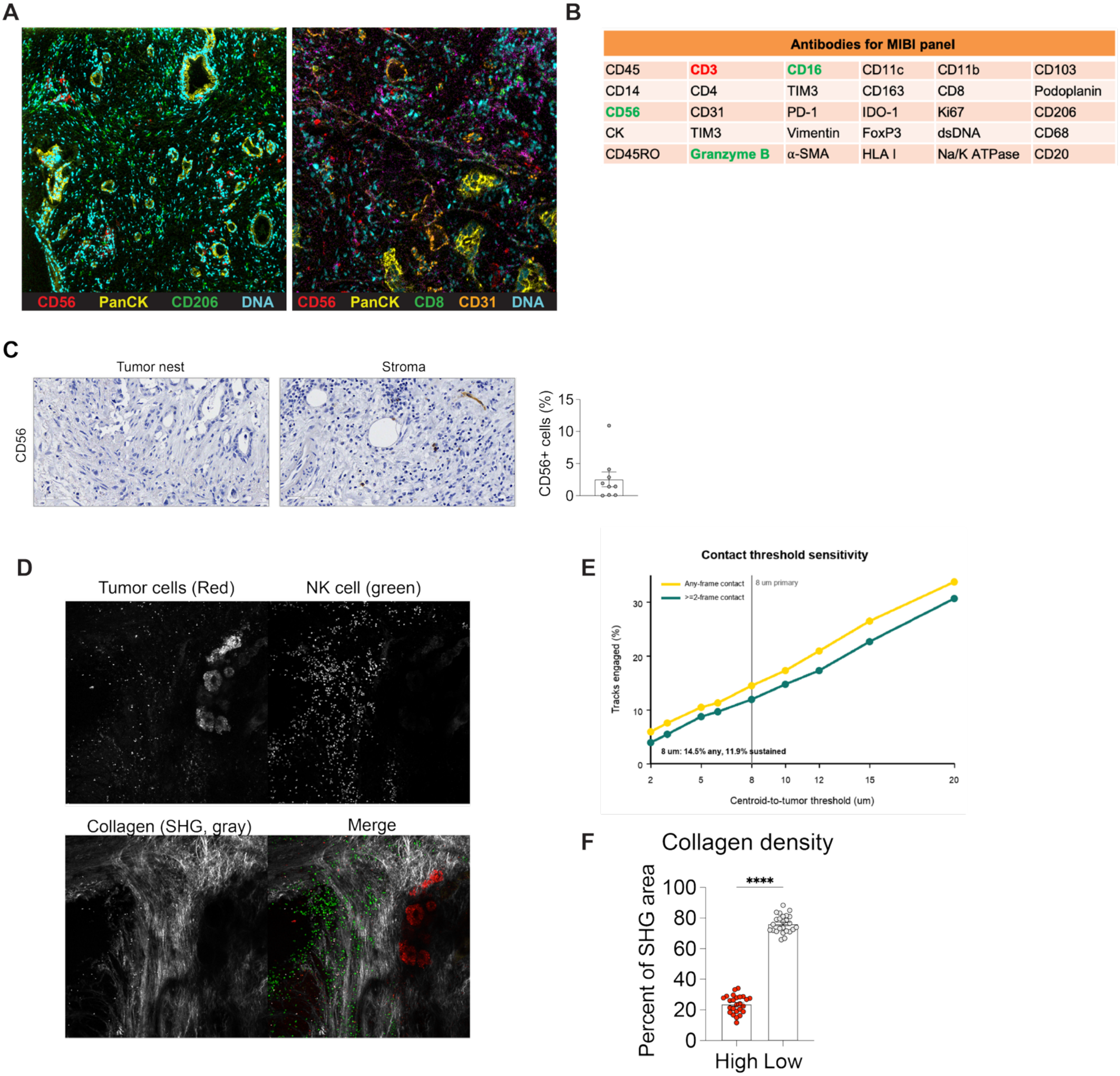
Multiplex ion beam imaging of PDAC, and multiphoton laser-scanning microscopy and analysis of NK cell dynamics on live tumor slices. Supports Figure 1. (**A**) Representative MIBI images with additional markers on sections shown in Figure 1. (**B**) Panel of protein markers evaluated in MIBI spatial imaging. (**C**) Representative IHC images of primary human PDAC tissue stained for CD56 along with CD56 quantification. n=9 tumors. (**D**) Gray single channel and merged images from MPLSM of tumor slice presented in Figure 1H. (**E**) Distance thresholding for defining a NK and tumor cell engagement. 8 microns was utilized as the distance threshold in our analysis. (**F**) Percent of SHG area classified as high or lower density collagen by Otsu thresholding analysis of MPLSM images represented in Figure 1H. ****P<0.0001 by Mann-Whitney t-test. All data are presented as mean ± SEM. *P<0.05, **P<0.01, ***P<0.001 and ****P<0.0001

**Supplemental Figure 2.**
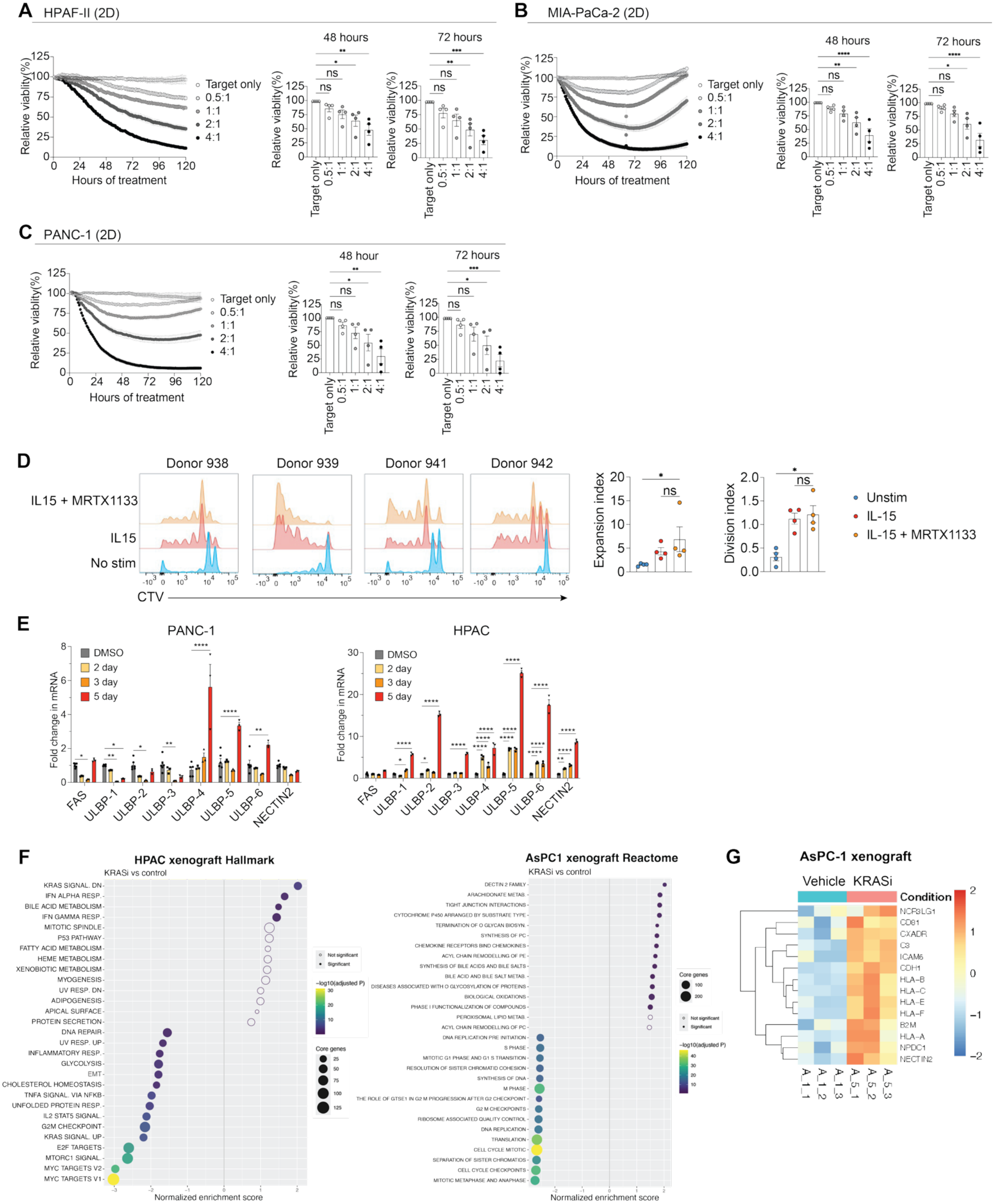
NK cell cytotoxicity against PDAC cells and the impact of KRAS inhibition. Supports Figure 2. (**A-C**) Tumor viability curves and bar plots of viability at indicated time points from real-time Incucyte 2D killing assays with HPAF-II (A), MIA-PaCa-2 (B), and PANC-1 (C) tumor cell lines co-cultured with PBNK cells at indicated effector-to-target (E:T) ratios. Four PBNK donors (n=4 biological replicates) per cell line. One donor shown with technical replicates for comparison. (**D**) Histograms, expansion index and division index of PBNK cells with IL-15 (1ng/mL) and KRASi (MRTX1133, 1μM) treatment in a 7-day Cell Trace Violet proliferation assay. Data shown for four NK donors (n=4 biological replicates). *P=0.0162 (expansion index) and *P=0.0372 (division index) by Kruskal-Wallis test with post-hoc Dunn’s multiple comparison. (**E**) qRT-PCR fold-change in mRNA expression for transcripts in PANC-1 and HPAC cells treated with KRASi (MRTX1133, 1μM) for indicated duration. (**F**) Gene signature enrichment plots from ClusterProfiler enrichment analysis of RNA-sequencing of KRASi (MRTX1133) vs. vehicle treated HPAC and AsPC-1 xenografts from Hallin et al. 2022^2^. (**G**) Heatmap depicting expression of immune interaction genes from leading-edge analysis of “Reactome Immunoregulatory Interactions Between A Lymphoid And A Non-Lymphoid Cell” gene set comparing KRASi (MRTX1133) or vehicle treated AsPC-1 xenografts from (F). All data are presented as mean ± SEM. *P<0.05, **P<0.01, ***P<0.001 and ****P<0.0001

**Supplemental Figure 3.**
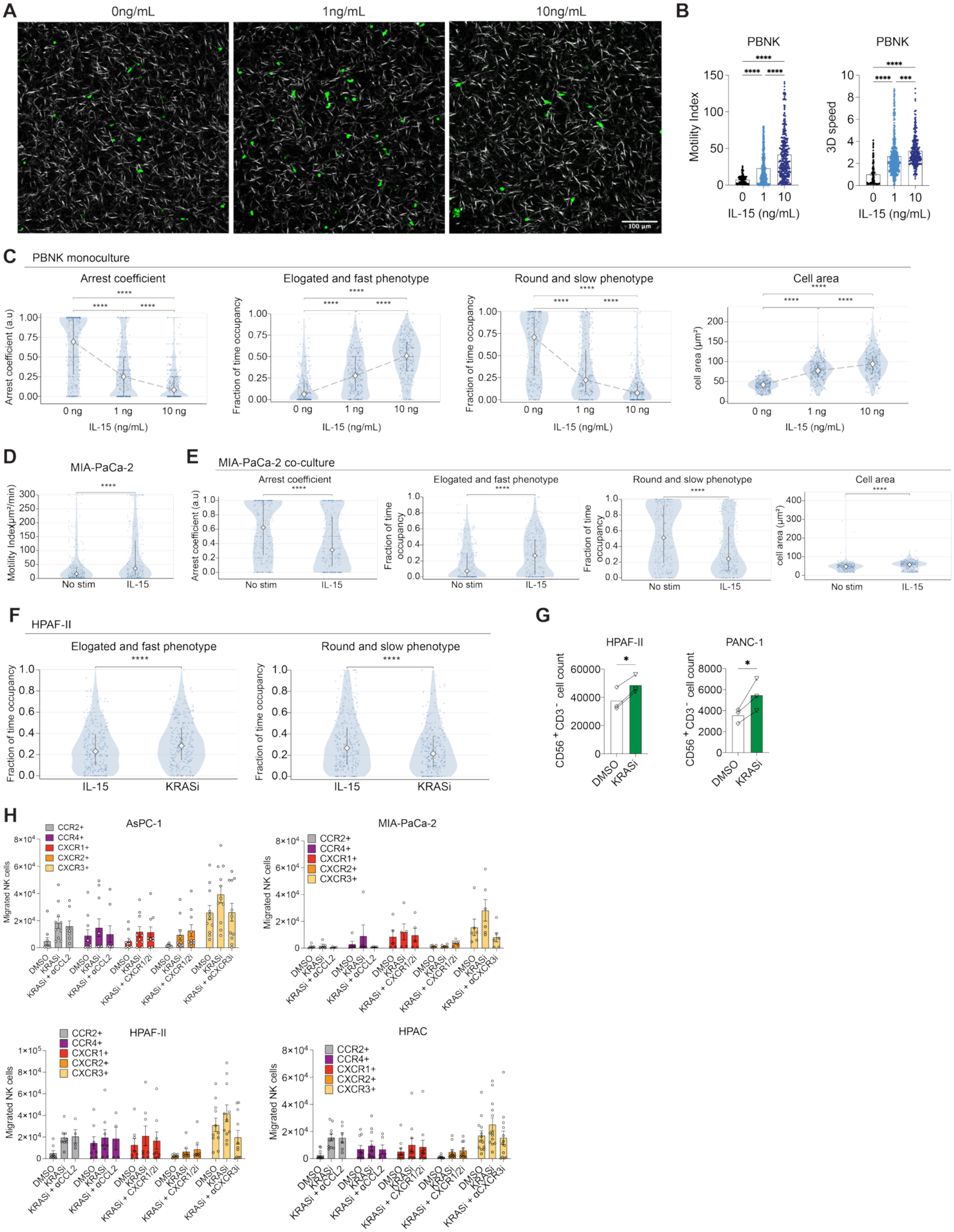
Analysis of NK cell migration phenotype and chemokine receptors involved. Supports Figure 3. (**A-B**) MPLSM images (A), motility index and 3D speed (B) of PBNK cells (green) in 3D collagen gels primed overnight and maintained in hIL-15 at indicated concentration. Scale bar: 100μm. ****P<0.0001 by Kruskal-Wallis test with post hoc Dunn’s multiple comparison testing. (**C**) Single cell motility and morphological characteristics of NK cells in (A). n=2 PBNK donors. (**D**-**E**) Motility index (D) and single cell characteristics of PBNK cells in 3D collagen matrices with MIA-PaCa-2 tumor cells with IL-15 stimulation (1ng/mL) imaged by MPLSM. n=1 biological replicate. (**F**) Fraction of PBNK cells with elongated-and-fast or round-and-slow phenotype in 3D collagen matrices with HPAF-II cells treated with DMSO or KRASi (MRTX1133, 1μM) and imaged by MPLSM. HPAF-II cells in 3D matrices were pretreated with KRASi or DMSO for 48 hours prior to addition of PBNK cells. N=3 biological replicates. (**G**) Number of migrated PBNK cells in Transwell assays with HPAF-II or PANC-1 tumor cells treated with DMSO or KRASi (MRTX1133, 1μM). Tumor cells were pretreated with KRASi or DMSO for 48 hours prior to addition of PBNK cells. Each paired data point represents one PBNK donor per cell line (n=3 biological replicates). *P<0.05 by Welch’s t-test. (**H**) Number of migrated PBNK cells with expression of specified chemokine receptor in Transwell assays with AsPC-1, MIA-PaCa-2, HPAF-II or HPAC tumor cells upon indicated treatments. Corresponds to normalized data presented in Figure 3H. For (C-F), ****P<0.0001 by Mann-Whitney test (2 groups) or Kruskal-Wallis test with post hoc Dunn’s multiple comparison. All data are presented as mean ± SEM. *P<0.05, **P<0.01, ***P<0.001 and ****P<0.0001

**Supplemental Figure 4.**
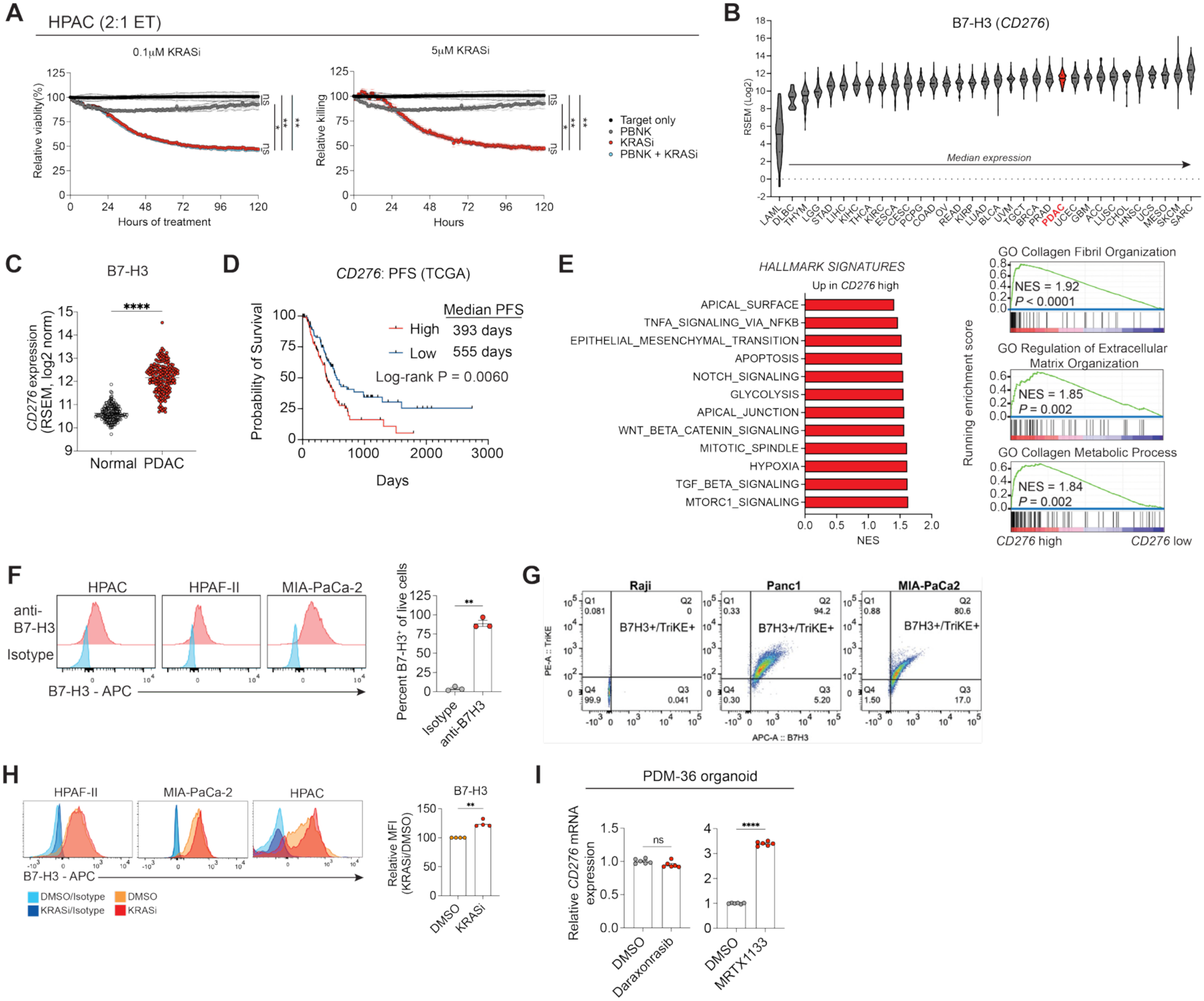
B7-H3 as a tumor antigen for NK cell engager therapy. Supports Figure 4. (**A**) Relative viability curves from Incucyte real-time killing assays of HPAC cells co-cultured with PBNK cells at a 2:1 E:T ratio and treated with KRASi (MRTX1133, 1μM) treatment for 5 days. Two PBNK donors (n=2 biological replicates). One donor shown. Corresponds to data in Figure 4A. (**B**) mRNA expression of B7-H3 (encoded by *CD276*) across various cancers from the TCGA PanCancer Atlas, arranged by median expression level. PDAC is highlighted in red. (**C**) B7-H3 (*CD276*) mRNA expression in normal pancreas versus PDAC. Normal pancreas expression is from GTEx. PDAC expression from TCGA PanCancer Atlas. ****P<0.0001 by Welch’s t-test. (**D**) Kaplan-Meier analysis comparing progression-free survival of patients in TCGA PanCancer Atlas cohort with low versus high (by median) mRNA expression of B7-H3 (*CD276*). N=177 patients (**E**) Normalized enrichment scores (NES) for Hallmarks signatures (left) and enrichment plots (right) for Gene Ontology stromal signatures enriched in PDAC tumors with high (by median) mRNA expression of B7-H3 (*CD276*) determined by GSEA. PDAC tumor RNA sequencing data is from the TCGA PanCancer Altas. N=177 patients. (**F**) Flow cytometry histograms and quantification of B7-H3 surface protein expression on PDAC cell lines. Data is shown as the mean expression for n=3 cell lines. (**G**) Flow dot plot depicting B7-H3 expression and B7-H3 TriKE binding to PDAC cells. Raji cells (negative control) do not express B7-H3. (**H**) Representative flow cytometry histograms and quantification of B7-H3 surface expression with 1μM KRASi (HPAF-II and HPAC: MRTX1133, MIA-PaCa-2: AMG-510) treatment of PDAC cell lines. Data shown as average of n=3 cell lines, with n=2 biological replicates for HPAC. **P=0.0026 by ratio-paired t-test. (**I**) qRT-PCR fold change in mRNA levels of *CD276* in PDM-36 organoids treated with MRTX1133 (1μM) or daraxonrasib (1μM) for 5 days. n=3 biological replicates. ****P<0.0001 by Welch’s t-test. All data are presented as mean ± SEM. *P<0.05, **P<0.01, ***P<0.001 and ****P<0.0001

**Supplemental Figure 5.**
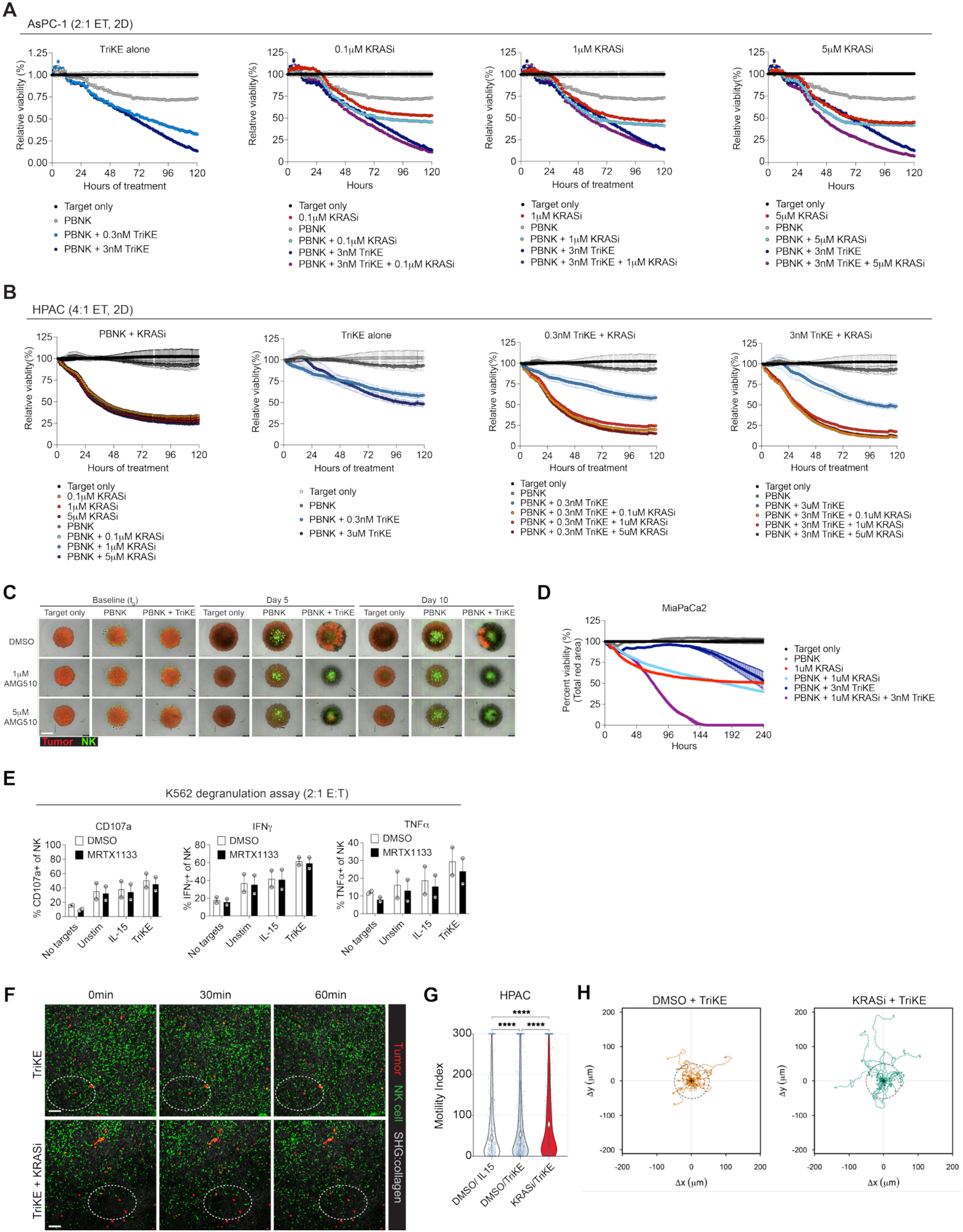
B7-H3 TriKE treatment in combination with KRAS inhibition enhances NK cell function. Supports Figure 4. (**A-B**) Relative viability curves from Incucyte assays with AsPC-1 (A) or HPAC (B) cells co-cultured with PBNK cells at indicated E:T ratio and treated with KRASi (MRTX1133) and B7-H3 TriKE at various concentrations. n=3 PBNK donors for HPAC, n=2 for AsPC-1. One representative replicate shown. HPAC data corresponds to data shown in Figure 4D. (**C-D**) Images (C) and quantification (D) of MIA-PaCa-2 spheroid from an Incucyte 3D killing assay with PBNK cells and indicated treatments. N=4 PBNK donors. One representative set of images and data is shown. (**E**) Quantification of CD107a (LAMP-1), IFN-γ, and TNF-α expression in PBNK cells co-cultured with K562 target cells with indicated treatments for 4 hours. (**F-H**) Single frame images (F) quantification of motility index (G) and spider-plots showing NK trajectories (H) from MPLSM imaging of PBNK cells and HPAC cells in 3D collagen matrices with indicated treatments. Dotted circle: 50μm radius. Spider-plots depict 50 random tracks for visualization. ****P<0.0001 by Kruskal-Wallis test with Dunn’s post hoc. All data are presented as mean ± SEM, except in (E), which is presented as violin plot with median and IQR. *P<0.05, **P<0.01, ***P<0.001 and ****P<0.0001

**Supplemental Figure 6.**
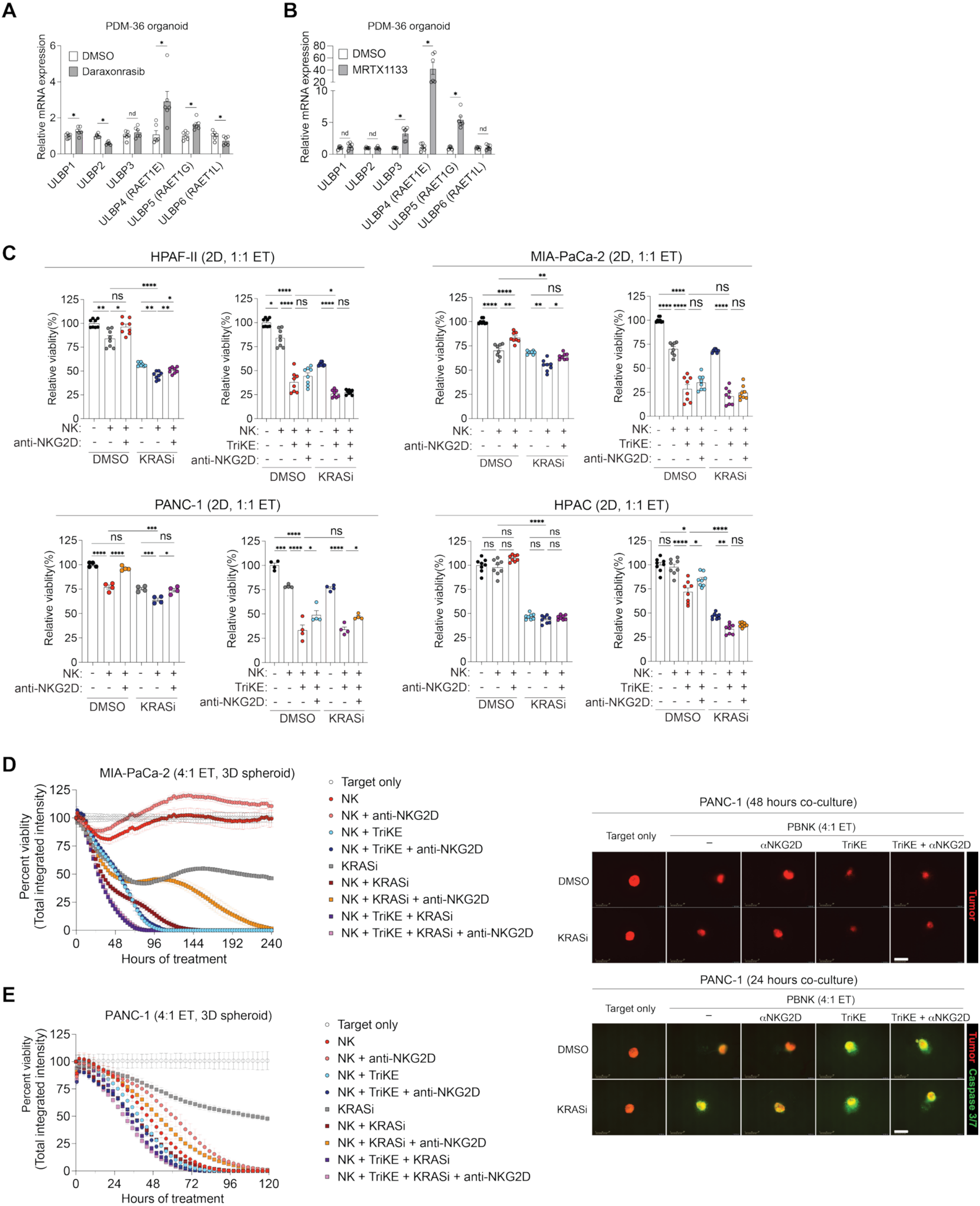
Enhancement in NK cell cytotoxicity with KRASi is dependent on NKG2D signaling. Supports Figure 4. (**A-B**) qRT-PCR fold-change in mRNA expression of indicated transcripts in PDM-36 human PDAC organoids treated with Daraxonrasib or MRTX1133. Each data point is a technical replicate from two (n=2) biological replicates for each treatment. *P<0.05 by Welch’s t-test with FDR correction. Nd, no discovery. (**C**) Relative viability of HPAF-II, MIA-PaCa-2, PANC-1 and HPAC cells in Incucyte real-time killing assays with indicated treatments and anti-NKG2D blocking antibody (10μg/mL). Each data point represents a technical replicate from two (n=2) PBNK donors per cell line, except n=1 for PANC-1. P value by one-way ANOVA with post hoc Šídák’s between the indicated groups. (**D**) Relative viability curve of MIA-PaCa-2 spheroids from an 3D Incucyte real-time killing assay with indicated treatments. Data corresponds to Figure 4N and 4O. (**E**) Relative viability curve and representative 48 hour and 24 hour images of PANC-1 spheroids from a 3D Incucyte real-time killing assay with indicated treatments. Two PBNK donors (n=2 biological replicates). One representative set of images shown. Data corresponds to quantification in Figure 4P. Scale bar = 800 μm. All data are presented as mean ± SEM. *P<0.05, **P<0.01, ***P<0.001 and ****P<0.0001

**Supplemental Figure 7.**
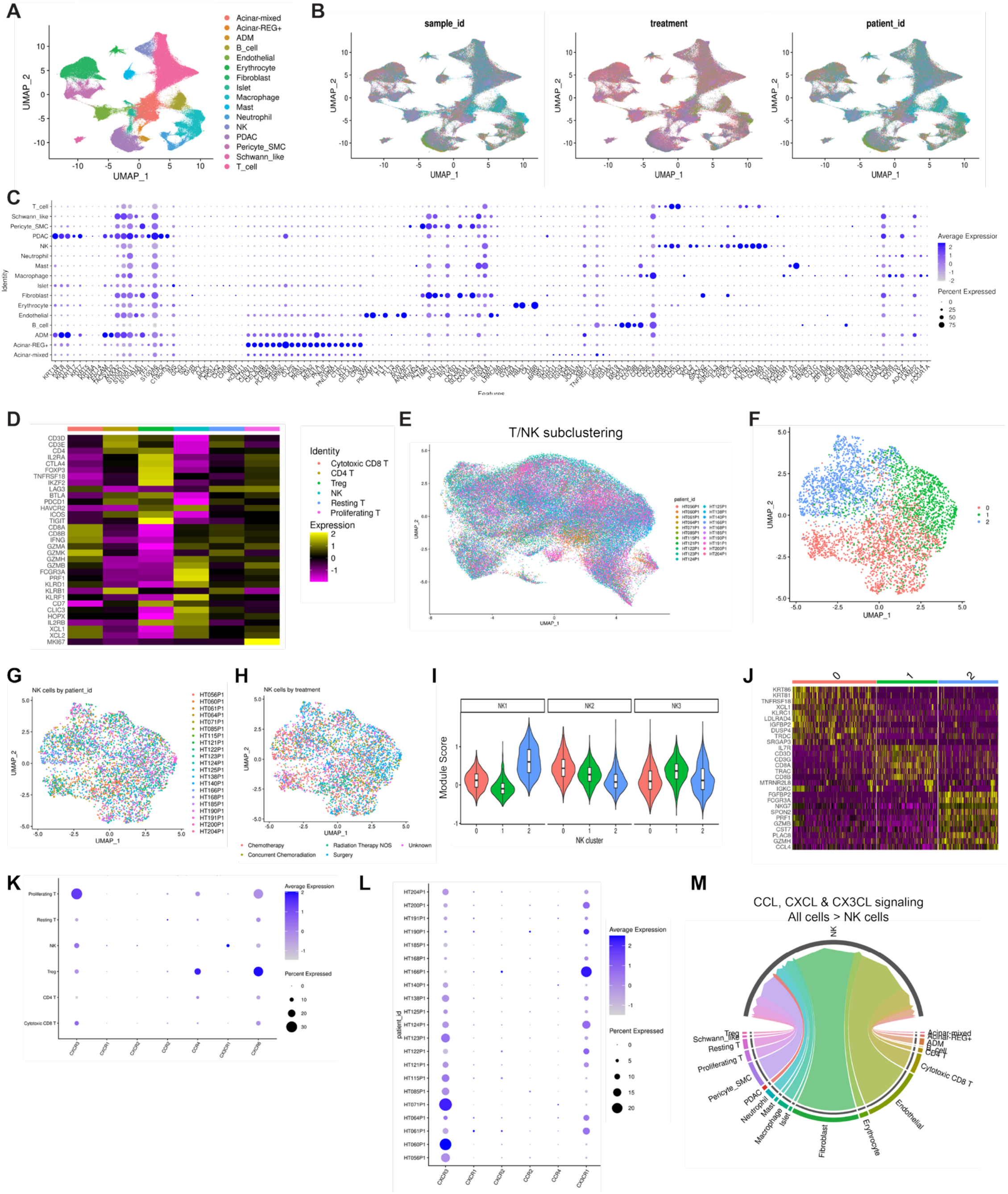
Single-cell RNA sequencing and cell-cell communication analysis in patient tumors. Supports Figure 5. (**A**) UMAP plot of cell types resolved from analysis of scRNA-seq data presented in Figure 5A. (**B**) UMAP plots showing effective Harmony integration of tumors and overlap of cell populations across samples, treatments, and patients/tumors. (**C**) Dot plot of markers defining major cell populations shown in (A). (**D**) Heatmap of gene markers used to define T and NK population clusters. (**E**) UMAP plot T and NK populations labeled by patient_id showing effective Harmony integration. (**F**-**H**) UMAP plots from NK cell population subclustering labelled by cluster number (F), patient_id (G) or treatment (H). (**I**) Violin plot depicting NK1, NK2 and NK3 module score across the three individual NK cell clusters in (F). (**J**) Heatmap of top 10 differentially expressed genes in each NK cluster. (**K**) Dot plot of chemokine receptor expression in T and NK cell populations identified in (D). (**L**) Dot plot of chemokine receptor expression in NK cells across different patients/tumors. (**M**) Chord diagram from CellChat analysis depicting inferred CCL, CXCL and CX3CL chemokine interactions between NK cells (receiver) and other intratumoral cell populations identified from scRNA-seq. Larger width of ribbon indicates a stronger interaction. Data is shown as the composite mean of the interactions for all tumors/patients in the scRNA-seq dataset (n=20). One tumor was excluded due to undetected ligand and/or receptor expression.

**Supplemental Figure 8.**
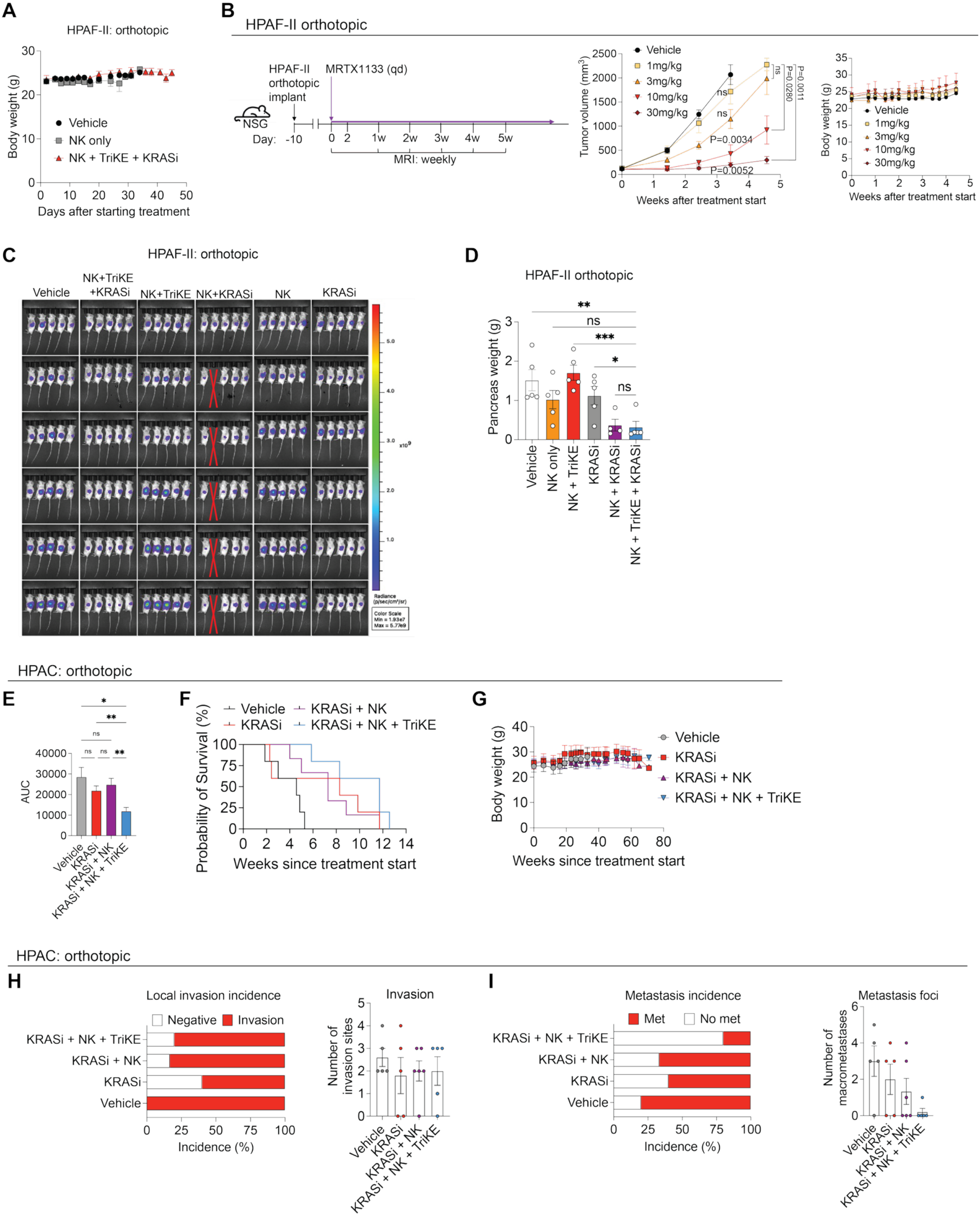
Pre-clinical efficacy of KRASi and B7-H3 targeting NK cell engager therapy. Supports Figure 6. (**A**) Body weight of mice with HPAF-II orthotopic tumors and indicated treatments over time. Corresponds to data shown in Figure 6A-6E. (**B**) Enrollment and treatment schematic, tumor volume and body weight of mice with orthotopically engrafted HPAF-II tumors that were treated with different doses of KRASi (MRTX1133) daily. N=4 mice per group. Tumor volume was measured by MRI weekly. P-values by mixed-effects model with post hoc Dunnett’s for comparisons with vehicle and 1 mg/kg treatment at final endpoint. (**C**) Bioluminescence images of mice with orthotopic HPAF-II tumors treated over time as indicated. Red “X” indicated a mouse that was excluded from analysis due to an early death that was related to treatment administration. (**D**) Final pancreas weights of mice bearing HPAF-II orthotopic tumors. N=5 mice per group, except n=4 for NK + KRASi cohort. *P=0.04, **P=0.0023 and ***P=0.0005 by ordinary one-way ANOVA with post hoc Dunnett’s. (**E**) Area under the curve analysis for HPAC orthotopic tumor volumes presented in Figure 6H. *P=0.0187, **P=0.0099, **P=0.0046 by Welch’s ANOVA and post hoc Dunnett’s T3 multiple comparison. (**F**) Disease-specific survival of mice with orthotopic HPAC tumors and indicated treatments (**G**) Body weight of HPAC tumor-bearing mice. (**H-I**) Local invasion and metastasis at endpoint in mice with orthotopic HPAC tumors with indicated treatments. For (E-I) n=5 for all groups, except n=6 for NK + KRASi group. All data are presented as mean ± SEM. *P<0.05, **P<0.01, ***P<0.001 and ****P<0.0001

**Supplemental Figure 9.**
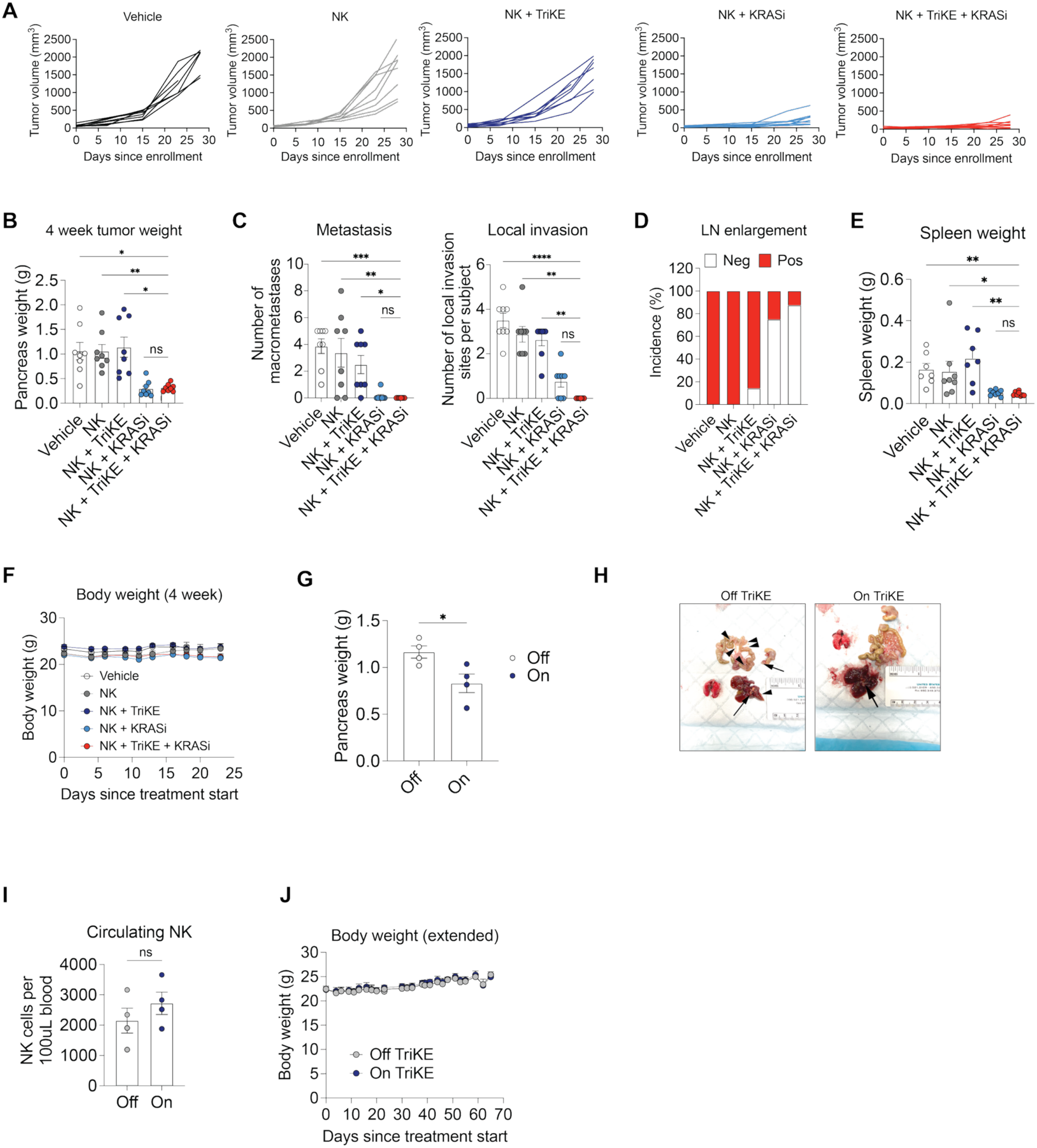
Combination of B7-H3 TriKE and KRAS inhibition enhances NK cell infiltration and prolongs disease control. Supports Figure 7. (**A**) Tumor volume for individual mice with orthotopic HPAC tumors across different treatment cohorts. Corresponds to tumor volume data presented in Figure 7B. (**B-E**) Endpoint measurements for mice in (A). (**F**) Body weight of mice in (A) over time. (**G**) Final pancreas weight of mice with HPAC orthotopic tumors with (“on”) and without (“off”) continuous B7-H3 TriKE treatment. *P=0.0361 by Welch’s t-test. (**H**) Representative necropsy photos of mice in (G), on versus off TriKE treatment. Arrowheads indicated metastasis and lymph node enlargement. Arrows indicate invasion. (**I**) Circulating NK cell numbers in mice from (G) at endpoint. ns, not significant, by Welch’s t-test. (**J**) Body weight of mice. For (G-J), n=4 mice per group. Corresponds to data shown in Figure 7E-7J. For (B, C and E), P values by one-way Welch’s ANOVA. All data are presented as mean ± SEM. *P<0.05, **P<0.01, ***P<0.001 and ****P<0.0001

